# Environment associations and genetic diversity reveal vulnerability to global change for a widespread tree species at risk

**DOI:** 10.64898/2026.12.10.772959

**Authors:** Kyra R. LoPiccolo, Lyne Touchette, Zane C. Smith, Margaret E. Staton, Nathalie Isabel, Jill A. Hamilton

## Abstract

Predicting population genetic vulnerability to climate change requires quantifying genotype-environment relationships and assessments of the evolutionary potential populations may have to modify those relationships. These assessments often emphasize the relationship between standing genetic variation and above-ground climatic gradients to project genomic offset. However, integrating above- and below-ground genotype-environment associations with estimates of evolutionary potential may identify populations where environmental mismatch coincides with reduced adaptive capacity. Critically endangered black ash (*Fraxinus nigra*), a widespread, foundational wetland tree threatened by climate change and the invasive emerald ash borer, provides a model system to investigate how integration of population genomics with above- and below-ground environments can identify populations of conservation concern.

We characterized genomic structure and population genetic diversity for black ash across its distribution using 76,195 SNPs from ddRADseq. We evaluated the contributions of above- and below-ground environmental gradients to genomic variation and used those relationships to project potential genomic offset under future climates. To identify priorities for regional species conservation, we developed a population genetic vulnerability index combining genetic diversity, inbreeding, effective population size, and genomic offset projections.

Genomic structure followed a longitudinal gradient, with above- and below-ground environments influencing the distribution of genomic variation. Below-ground gradients increased the discrepancy between genomic composition projections, particularly in the species’ northeastern range, indicating that inclusion of below-ground gradients can modify above-ground genomic turnover projections. Genomic offset was greatest in eastern populations, particularly in Nova Scotia and Newfoundland, where contemporary genomic composition was associated with moisture gradients and is projected to change. These populations also exhibited reduced genetic diversity, smaller effective population size, and increased inbreeding, suggesting reduced evolutionary potential.

Overall, integrating population genetic metrics with genomic offset identified populations and regions where limited evolutionary potential coincided with mismatch to future environmental change, informing conservation action for a widespread species at risk.

## Introduction

The persistence of many forest tree species is increasingly challenged by rapid shifts in climate and the emergence of novel biological threats, including invasive pests and pathogens (Boyd et al., 2013; Forzieri et al., 2022; Seidl et al., 2017). In part, persistence will depend upon the capacity of populations to evolve and adapt using standing genetic variation (Aitken et al., 2008; Hereford, 2009; Howe et al., 2003; Savolainen et al., 2007). Identifying genetic variation associated with both above- and below-ground environments can provide critical data needed to guide climate-informed conservation action (Alberto et al., 2013; Razgour et al., 2019; Savolainen et al., 2007). However, there is increasing evidence of a decoupling between historic and contemporary environmental selection gradients given the pace of climate change (Browne et al., 2019; Capblancq et al., 2023; Fitzpatrick et al., 2021; Francisco et al., 2025; Mayol et al., 2020; Sáenz-Romero et al., 2016; Verrico et al., 2026). Thus, quantifying current and predicting future genotype-environment relationships will be valuable to climate-informed species management (Fitzpatrick & Keller, 2015; Leites & Benito Garzón, 2023; Parmesan, 2006; Rehfeldt et al., 2018; Sáenz-Romero et al., 2016).

A populations’ evolutionary potential depends on the amount and distribution of standing genetic variation upon which natural selection can act (Jump et al., 2009; McLaughlin et al., 2025). Maintaining standing genetic variation is therefore essential for preserving evolutionary potential needed to respond to global change (Aitken et al., 2024; Holderegger et al., 2006). Populations with reduced diversity, elevated inbreeding, or small effective population sizes may be susceptible to random loss of genetic variation, reducing their adaptive potential (Forester et al., 2022; Razgour et al., 2019). However, these population genetics metrics alone do not indicate whether standing genetic variation will be sufficient to maintain population fitness as environmental conditions change. Predicting population evolutionary potential therefore requires consideration of not only the amount and distribution of standing genetic variation across populations, but also the environmental conditions under which that variation evolved (Aitken et al., 2024; Barratt et al., 2024).

Traditionally, genotype-environment associations (GEA) have emphasized relationships with above-ground climate gradients (Dauphin et al., 2021; Fitzpatrick & Keller, 2015; Rellstab et al., 2015). However, there is growing evidence that genotype-environment relationships reflect associations across multiple dimensions of the environment, including above- and below-ground gradients (Abebaw & Feleke, 2026; Manzanedo et al., 2018; Misiewicz & Fine, 2014; Pregitzer et al., 2010; Pugnaire et al., 2025; Smith et al., 2012). Despite the importance of below-ground environments to species presence and persistence across the landscape (Buri et al., 2020; Ni & Vellend, 2024), these factors are rarely included in GEA analyses. This is important given above-ground environments can shift over relatively short timescales, while below-ground environments, often associated with underlying geology, change over longer timescales (Lawrence et al., 2013; Tugel et al., 2005). Consequently, considering both above- and below-ground environments may provide a more comprehensive understanding of the environmental gradients shaping genomic variation and improve predictions for how existing genotype-environment relationships may be altered under future climate change (Rellstab et al., 2015; Savolainen et al., 2007).

Genomic offsets estimate the magnitude of genomic change required for populations to maintain relationships with contemporary local environmental conditions (Fitzpatrick & Keller, 2015). Although genomic offsets do not directly estimate realized maladaptation, these measures can identify populations where genomic composition is projected to be mismatched under future environments (Lind & Lotterhos, 2025; Lotterhos, 2024). However, populations with similar projected genomic offsets may differ in their capacity to respond to environmental change, depending on the distribution of standing genetic variation. Combining offset measures with population genomic statistics, including estimates of genetic diversity, inbreeding, and effective population size, may identify populations where future climatic mismatch coincides with increased genetic vulnerability that impacts populations’ evolutionary potential (Barratt et al., 2024; Razgour et al., 2018). For widespread species experiencing significant demographic declines, this is particularly useful. Genetic vulnerability measures may provide a means to prioritize populations for ex situ conservation and climate-informed species management where conservation resources are limited.

One such species is critically endangered black ash (*Fraxinus nigra* Marshall), a foundational wetland tree distributed across northeastern North America (Little, 1973). Black ash spans a large longitudinal gradient, from the continental environments of central Manitoba (Canada), and Minnesota (United States) to the maritime environments of Atlantic Canada and the Northeastern United States. It is foundational to poorly drained wetland environments where it forms pure stands, regulating site hydrology and understory light availability (Springer & Dech, 2021; Tardif et al., 1994). Its distribution also extends to more mesic, well-drained environments, where it occurs as a component of mixed hardwood stands (Costanza et al., 2017; Wotherspoon et al., 2026). This variation in soil moisture and nutrients emphasizes the need to quantify GEAs for above- and below-ground environmental gradients. Furthermore, it is a cultural keystone as a part of the creation story of the Wabanaki people and a species with diverse traditional economic values, including basketry, ceremonies, fish traps, and gifts (Boudreault et al., 2026; Costanza et al., 2017). Although it is widespread, black ash is critically endangered due to the impact of the invasive emerald ash borer (EAB, *Agrilus planipennis* Fairmaire), which continues to decimate populations across the species’ native range. Recent projections of EAB spread and black ash basal area decline using the US Forest Service Forest Inventory and Analysis (FIA) data, suggest black ash will lose over 95% of its basal area by 2040 (Haack et al., 2002; Siegert et al., 2023). Black ash therefore provides a valuable system for creating landscape genomics resources needed to prioritize climate-informed species management and conservation action.

Here, we integrate population genetic statistics, above- and below-ground GEAs, and gradient forest modeling to assess how neutral and adaptive evolutionary processes have shaped genomic variation across the range of black ash and how these patterns may influence vulnerability to future environmental change. Specifically, we ask: (1) how is genetic variation structured across the species range; (2) to what extent do geography, climate, soil, and their interactions influence genetic structure across the landscape; (3) how does the inclusion of below-ground environmental gradients alter projections of genomic turnover and offset under future climate change; and (4) can we use our understanding of population genetic summary statistics alongside genomic offset to predict population genetic vulnerability and prioritize conservation efforts? By integrating contemporary measures of genetic diversity with projected genomic offset, we identify black ash populations where reduced evolutionary potential coincides with an increased probability of genomic mismatch under future climates, providing a framework for prioritizing conservation efforts across a geographically widespread species at risk.

## Methods

### Sampling and DNA extraction

Leaf tissue was sampled from 1005 individuals spanning 127 populations of black ash (mean = 8 indv./pop) across the species’ natural distribution in the United States (n = 541) and Canada (n = 464) (Table S1). Populations were separated by at least 30km, with individual trees sampled at least 100m apart to minimize sampling of close relatives. Leaf tissue was silica-dried to preserve DNA integrity or air-dried when silica gel was unavailable.

Total genomic DNA was extracted from 20mg of dried leaf tissue using the Macherey-Nagel NucleoSpin Plant II kit with minor modifications (Supplementary Note 1). DNA concentration and quality were quantified using the NanoDrop 1000 Spectrophotometer (Thermo Fisher Scientific; Waltham, MA, USA) and DNA integrity was evaluated by gel electrophoresis. Extracted DNA samples had an average concentration of 76.41ng/µl and average purity ratio (260/280) of 1.68.

### Genomic library preparation and ddRADseq

Double-digestion restriction-site associated DNA sequencing (ddRADseq) libraries were prepared at the Institute of Integrative Biology & Systems, University of Laval, using restriction enzymes EcoRI (methylation sensitive) and MseI (methylation insensitive) following the protocol of Parchman et al., 2012 (Supplementary Note 2). Equimolar pooled libraries were sequenced at the University of Connecticut on the Illumina NovaSeq 6000 platform using 150bp paired-end reads (Illumina, San Diego, CA, USA).

### Read mapping and SNP calling

Sequencing reads were demultiplexed using the ‘process_radtags’ function in STACKS v2.68 allowing zero barcode sequence mismatches (Catchen et al., 2011). Read trimming and mapping were performed using dDocent v2.9.8 (Puritz et al., 2014). Briefly, TRIMMOMATIC removed Illumina adapter sequences and bases with a quality score below 20 (Bolger et al., 2014).

Trimmed reads were then aligned to haplotype 1 of the *F. nigra* reference genome (Bioproject: PRJEB123006; Smith et al., *in prep*) using BWA (Li & Durbin, 2009) with default parameters (A = 1, B = 3, O = 5). The resulting BAM files were sorted and indexed using SAMtools (Li et al., 2009). Across samples, 95.3% of reads mapped to the reference genome with mapping quality scores greater than 30, yielding an average genome coverage of 2.5% and mean per-sample depth of 13.5 reads at covered sites. Sequencing depth was calculated in ANGSD (-doDepth, -doCounts), retaining uniquely mapped reads with mapping and base quality greater than 20 (Korneliussen et al., 2014). A total of 168 individuals with consistently low sequencing depth were removed, leaving 837 individuals.

To account for the potential uncertainty in genotype calling while retaining information across individuals and the genome, we used ANGSD v0.933 to estimate genotype-likelihoods (Korneliussen et al., 2014). This program calculates a genotype likelihood for each polymorphism based on the depth of aligned reads, mapping scores, and sequencing quality. Genotype likelihoods were estimated using the SAMtools model (-GL 1) and exported in Beagle-format (-doGlf 2). Major and minor alleles and allele frequencies were directly estimated using genotype likelihoods (-doMajorMinor 1, -doMaf 1). To minimize sequencing errors, we applied a series of quality filters for low-confidence loci and potentially repetitive genomic regions. SNPs were filtered to retain biallelic loci with minor allele frequencies (MAF) > 0.02, present in at least 50% of individuals, uniquely mapped, and with mapping and base quality scores > 20. Base alignment quality (BAQ) adjustment was enabled (-baq 1) to account for uncertainty in read alignment (Li, 2011). Each site had a minimum per-individual depth of three reads and a maximum per-individual depth of 45 reads for inclusion in downstream analysis.

Individuals with a high proportion of low-confidence genotypes were identified using posterior genotype probabilities derived from genotype likelihoods (Korneliussen et al., 2014). For each individual, we quantified genotype call confidence as the proportion of SNPs with a maximum posterior genotype probability > 0.9. Individuals with fewer than 40% high confidence SNPs (n=121) were excluded from downstream analyses. Linkage disequilibrium was estimated using ngsLD (Fox et al., 2019) and one locus from each pair with r^2^ > 0.5 in a 50kb window was removed to reduce linkage among retained SNPs. After filtering, 716 individuals spanning 106 populations and 76,195 SNPs were retained. All 716 individuals were used to assess range-wide genetic structure, whereas subsequent population-level analyses included only populations represented by at least four individuals, resulting in a subset of 642 individuals across 57 populations with between 4-24 individuals per population (Tables S1–S2).

### Analysis of range-wide genetic structure

To assess range-wide genetic structure, a principal component analysis (PCA) was performed for all individuals using ‘pcangsd’ with a maximum of 200 iterations to promote model convergence (Meisner & Albrechtsen, 2018). Individual ancestry proportions were estimated using NGSadmix (Skotte et al., 2013), evaluating 1-15 genetic clusters (k) with 10 replicate runs per k to account for model uncertainty. The most likely number of genetic clusters was determined by examining changes in log-likelihood across successive k-values.

To quantify population differentiation, pairwise F_ST_ was calculated within the ANGSD realSFS subprogram using genotype likelihood-based site frequency spectrums (Korneliussen et al., 2014). To test if population genetic distance increased with geographic distance, isolation by distance (IBD) was evaluated using a mantel test with the mantel() function in the R package ‘vegan’ (Oksanen et al., 2001). The test was performed for 999 permutations using pairwise F_ST_ as the genetic distance matrix and Haversine geographic distances between populations converted to kilometers using the distHaversine() function in the R package ‘geosphere’ (Hijmans, 2026).

### Population-level estimates of inbreeding, heterozygosity, nucleotide diversity, Tajima’s D, and effective population size

To characterize standing genetic variation within and among populations, we estimated expected heterozygosity (H_e_), observed heterozygosity (H_o_), and the inbreeding coefficient (F_IS_) for the subset of 57 populations with at least four individuals/population (n = 642). Posterior genotype probabilities were converted to expected allele dosages per individual using P(AB) + 2 × P(BB), where P(AB) and P(BB) are the posterior probabilities of the heterozygous and alternate homozygous genotypes, respectively. Within each population, the alternate allele frequency (p) was estimated by dividing the mean expected dosage by two. Expected heterozygosity (H_e_) was calculated as 2p(1 − p), averaged across loci within each population. Observed heterozygosity (H_o_) was estimated as the mean posterior probability of heterozygosity (P(AB)) across loci within each population. Population-specific inbreeding coefficients (F_IS_) were calculated as 1 – (H_o_ / H_e_).

Nucleotide diversity (π; Nei & Li, 1979) was estimated to characterize sequence level variation within each population. Additionally, Tajima’s D (Tajima, 1989) was estimated to quantify whether populations contained an excess or deficit of rare alleles which may result from demographic processes or natural selection. For each population, site allele frequency likelihoods (SAFs) were calculated using the reference genome to polarize the site frequency spectrum (SFS) (-doSaf 1). Maximum-likelihood unfolded SFS were then estimated from the corresponding SAF using the realSFS sub program in ANGSD and used to estimate nucleotide diversity and Tajima’s D (-doThetas 1). Genome-wide estimates of nucleotide diversity and Tajima’s D were summarized across the genome using thetaStat (Korneliussen et al., 2014).

Finally, contemporary effective population size (N_e_) was estimated for each population using a linkage disequilibrium-based approach to assess the relative influence of genetic drift and identify populations that may be more susceptible to long-term genetic erosion (Braude & Low, 2010). Because the LD-based N_e_ estimator implemented in the ‘ldNe’ function of the StrataG package (Archer et al., 2017) operates on diploid genotypic data, we generated discrete genotype calls from genotype likelihoods in ANGSD. SNPs lacking sufficient statistical support for genotype calls were excluded during this process, reducing the SNP dataset from 76,195 to 62,803 for N_e_ estimation. Contemporary N_e_ was then estimated independently for each population using the ‘ldNe’ function and a MAF threshold of 0.02.

### Quantifying the influence of geography, climate, and soil characteristics on genomic variation

Historical climate data were obtained from ClimateNA (Wang et al., 2016) which integrates PRISM (Daly et al., 2008) and WorldClim data (Hijmans et al., 2005) at a 1km spatial resolution for each of the 57 population origins. Annual climatic averages for the period 1961-1990 were extracted for 25 climate variables as this range likely reflects the climatic conditions that shaped contemporary genomic composition. Below-ground environmental gradients were obtained from SoilGrids at 1km resolution (Poggio et al., 2021), which provides predictions of 13 soil properties across six depth intervals. Given correlations among depth intervals (Figure S1) and the shallow rooting depth of black ash (Gucker, 2005), only the variables within the 0-5 cm layer were retained.

Pearson correlation tests were used to assess collinearity between environmental predictor variables, excluding one variable from each pair with r > |0.75|. In total, seven above-ground and seven below-ground ecologically relevant environmental variables with limited correlation were retained (Figure S2-3). Climate variables included mean annual temperature (MAT, °C), mean annual precipitation (MAP, mm), continentality (TD, °C), mean summer precipitation (MSP, mm), Hargreaves climate moisture deficit (CMD, mm), precipitation as snow (PAS, mm), and relative humidity (RH, %). Soil variables included bulk density (bdod, cg/cm^3^), cation exchange capacity (cec, mmol/kg), nitrogen content (nitrogen, cg/kg), soil organic carbon (soc, dg/kg), pH (pH×10), sand content (sand, g/kg), and volumetric water content at 1500kPa (wv1500, 10^-3^cm^3^cm^-3^). A scaled and centered principal component analysis (PCA) was performed on all 14 variables using the ‘prcomp’ function in R to identify the multivariate environmental gradients associated with population origin (Figure S4).

A partial redundancy analysis (pRDA) was used to quantify the contribution of geographic, climatic, and below-ground soil variables to standing genetic variation. Population allele frequencies were used as the response matrix, with latitude and longitude representing geography, the seven climate variables representing above-ground environments, and the seven soil variables representing below-ground environments. Predictors were scaled using R’s scale function, and pRDA was performed using the ‘rda’ function in the R package ‘vegan’ (Oksanen et al., 2001). Variance partitioning was performed to quantify the effect of each explanatory group and their interactions to genetic variation among populations.

### Detection of outliers associated with environmental gradients

Redundancy analysis was performed to identify SNPs most strongly associated with climate and soil variables, using population allele frequencies as the response and the fourteen climate and soil variables as predictors (Forester et al., 2018). Environmentally associated SNPs were identified as loci with loadings exceeding four standard deviations from the mean on any of the first three RDA axes (Capblancq & Forester, 2021).

To test associations between environmental gradients and allele frequencies after accounting for population structure, we performed a pRDA using climate and soil variables as predictors and PC1 and PC2 from the range-wide genetic PCA as conditioning variables (Figure 1B). Conditioning on the genetic PCs accounts for broad-scale genetic structure that could otherwise confound environmental associations (Rellstab et al., 2015).

**Figure 1:**
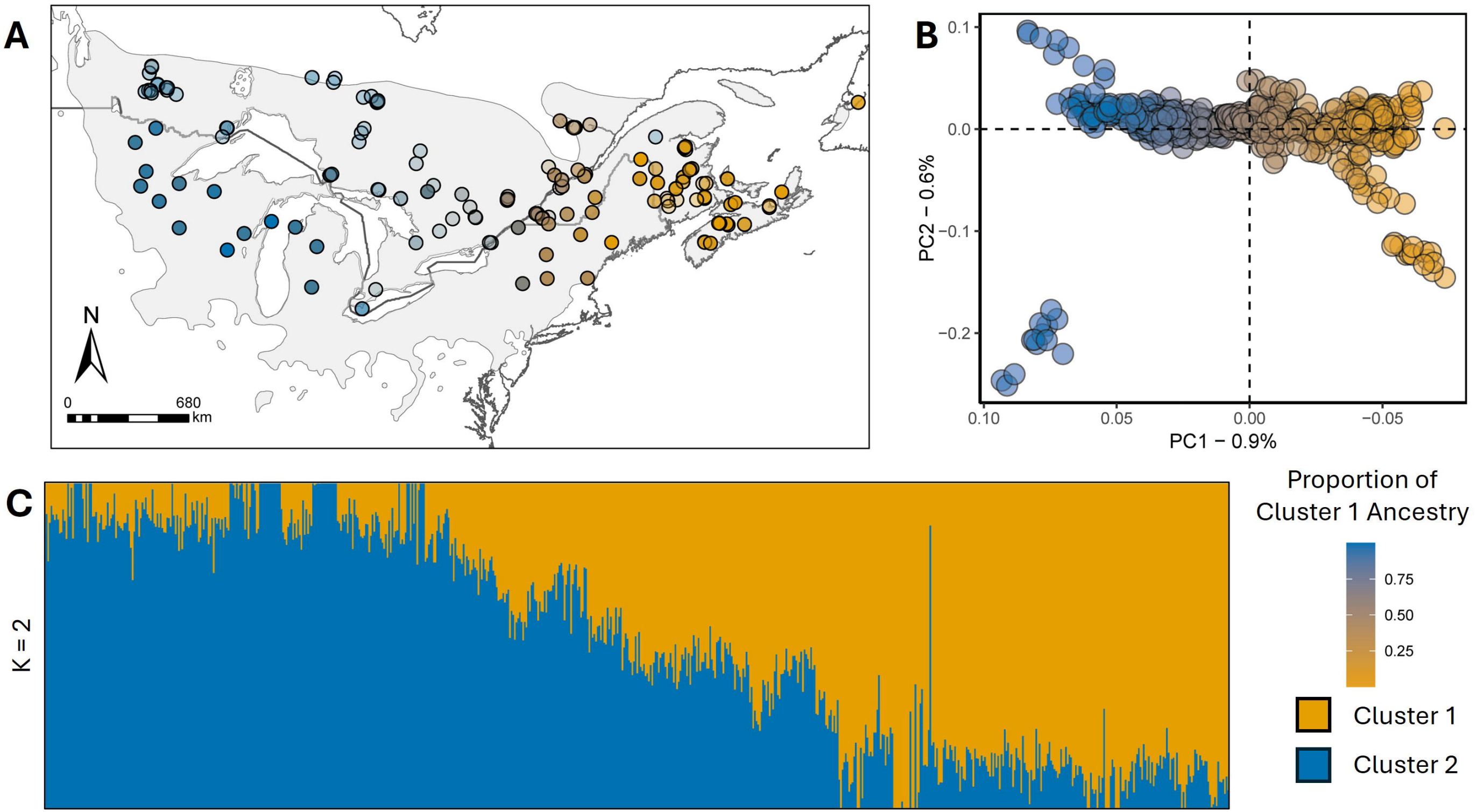
A) Locations of 716 black ash individuals from 106 locations sampled across the species’ range (grey) for landscape genomic analysis. Each point in A and B represents one individual and is colored by the admixture proportion based on K = 2 as estimated by NGSadmix (Skotte et al., 2013). B) Principal component analysis of 716 individuals from genotype likelihoods for 76,195 SNPs. C) Genomic structure of black ash based on K = 2. Each bar represents one individual and individuals are ordered by longitude.

### Predicting genetic composition using GEAs

Gradient forest (GF) (Ellis et al., 2012) was used to quantify associations between population allele frequencies and environmental gradients, identifying environmental variables most important for explaining changes in allele frequency across the species’ range (Fitzpatrick & Keller, 2015). Predicted changes in allele frequencies along environmental gradients, termed genomic turnover, were then mapped to visualize spatial patterns of genomic composition. To evaluate the relative contribution of both above- and below-ground environments to genomic turnover, we created GF models using three predictor sets: (1) climate and soil variables combined, (2) climate variables only, and (3) soil variables only (Figure S5). All models were built using the ‘gradientForest’ package in R (Ellis et al., 2012) with 500 trees. To visualize spatial variation in predicted genomic composition, the first three predicted axes were mapped to RGB color values and combined for each grid cell (Fitzpatrick & Keller, 2015).

To assess if patterns of predicted genomic turnover were driven primarily by genome-wide genetic structure or by environmentally associated outlier SNPs, additional GF models were fit using all SNPs. Predicted genomic composition was compared between models using Procrustes analysis, and Procrustes residuals were mapped across the landscape to visualize where predicted genomic composition differed most between SNP datasets and predictor sets (Fitzpatrick & Keller, 2015).

For each GF model, contemporary genotype-environment relationships were used to project genomic composition under future climate scenarios. Genomic offset was calculated as the Euclidean distance between contemporary and projected future genomic composition for each raster cell, and can serve as an indicator of potential maladaptation to changed environmental conditions (Fitzpatrick & Keller, 2015). Because future soil data were not available at the spatial extent and resolution required for this analysis, soil variables were held constant between contemporary and future projections, reflecting the slower rate of soil change relative to anthropogenic climate change (Lawrence et al., 2013; Tugel et al., 2005). Genomic offset was calculated under three future emissions scenarios ranging in severity (SSP245, SSP370, and SSP585) (Riahi et al., 2017). SSP245 is a less severe climate change scenario assuming a decrease in carbon emissions, SSP370 is likely given the current rate of carbon output, and SSP585 is a worst-case scenario model assuming an increase in carbon emissions. For each SNP dataset and climate scenario, genomic offset was estimated using either (1) climate predictors only or (2) climate and soil predictors, resulting in 12 genomic offset models (2 SNP datasets x 3 emissions scenarios x 2 environmental predictor sets, Figure S5). Larger genomic offset values were interpreted as greater disruption of current GEAs and potentially a greater risk of maladaptation.

To evaluate the influence of soil predictors on genomic offset, paired climate-only and climate with soil models were compared for each SNP dataset and emission scenario. Pearson correlations between paired raster-cell offset estimates quantified spatial agreement (Archambeau et al., 2024). Relative changes in offset were calculated for each raster cell as 100 × (OffsetClimate+Soil − OffsetClimate) / OffsetClimate, with positive and negative values indicating increased and decreased offset, respectively, following the inclusion of soil predictors.

### Estimating relative population genetic vulnerability

To identify populations that may be particularly vulnerable to genetic erosion and future environmental change, we developed a relative population genetic vulnerability index integrating contemporary measures of nucleotide diversity, inbreeding, effective population size, and projected genomic offset (Barratt et al., 2024; Razgour et al., 2018, 2019). The index is intended to prioritize population conservation efforts for widespread species rather than provide an absolute estimate of extinction risk, maladaptation, or adaptive capacity.

For each population, nucleotide diversity represented standing genetic variation (McLaughlin et al., 2025; Nei & Li, 1979), effective population size indicated susceptibility to genetic drift and demographic impacts to standing genetic variation (Braude & Low, 2010; Hoban et al., 2021), and inbreeding represented excess homozygosity and non-random mating (Braude & Low, 2010). Genomic offset under SSP585 represented the maximum predicted disruption of contemporary GEAs under future environmental conditions. Prior to constructing the relative genetic vulnerability index, distributions and pairwise relationships among all four metrics were examined using summary statistics and Pearson correlations (Table S3, Figure S6). Effective population size was log-transformed to correct right-skew. All metrics were standardized using z-scores, and nucleotide diversity and effective population size were multiplied by −1 so that higher standardized values consistently indicated greater genetic vulnerability.

Relative genetic vulnerability was calculated as:

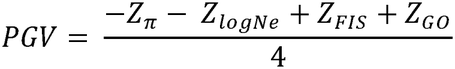

Where PGV is the population genetic vulnerability, *Z_π_* is the scaled nucleotide diversity, *Z_logNe_* is the scaled and log_10_ transformed effective population size, *Z_FIS_* is the scaled inbreeding coefficient, and *Z_GO_* is the scaled genomic offset. Populations with higher scores exhibited relatively reduced contemporary genetic diversity, decreased effective population size, increased inbreeding, and greater projected genomic offset. Because metrics were standardized relative to the sampled populations, the resulting scores represent relative population genetic vulnerability among the populations studied rather than an absolute measure of maladaptation or extirpation risk for the species.

To evaluate the robustness of population vulnerability rankings, we sequentially removed each metric and recalculated the population vulnerability score using the three remaining metrics. Using Pearson rank correlation coefficients, we evaluated the change in population-level vulnerability rankings between the primary and leave-one-metric-out scores. We also calculated the absolute change in rank for each population following removal of each metric from the PGV-score and summarized these changes using the mean and maximum rank change across populations. Finally, spatial patterns in population genetic vulnerability were visualized by mapping population-level scores at their sampling locations.

## Results

### Black ash exhibits a longitudinal gradient in genetic structure and diversity

Principal component analysis revealed the genetic structure of black ash largely followed a longitudinal gradient, with some differentiation at range peripheries. PC1 explained 0.9% of variation and separated western from eastern populations, whereas PC2 explained 0.6% of variation and separated populations by latitude (Figure 1B). Similarly, NGSadmix identified a west to east transition in ancestry, with individuals from Minnesota, Wisconsin, and Michigan comprising the ‘western’ cluster, and individuals from Maine, New Brunswick, Nova Scotia, Prince Edward Island, and Newfoundland comprising the ‘eastern’ cluster (Figure 1C). Overall, pairwise population differentiation was low (mean F_ST_ = 0.073, SD = 0.024). Genetic and geographic distances were weakly correlated, although the relationship was not statistically significant (Mantel test: r = 0.111, p = 0.054), providing limited evidence for isolation-by-distance.

Nucleotide diversity declined from west to east across the species’ distribution, ranging from 0.0052 to 0.0068 (Figure S7-8). Observed heterozygosity ranged from 0.177 to 0.191 (mean = 0.185, SD = 0.004), while inbreeding coefficients were low, ranging from −0.045 to 0.094 (mean = 0.041, SD = 0.029). Tajima’s D was generally negative, ranging from −0.73 to 0.13 (mean = −0.103, SD = 0.141). Finally, effective population sizes were low, ranging from two (BSC, Quebec, Canada, n = 4) to 1302 (MPL, Quebec, Canada, n = 11), with a mean of 133. Only three populations had estimated N_e_ greater than 500, whereas 25 populations had N_e_ < 50. Population level estimates of each statistic can be found in Table S4 and are visualized in Figure S7.

### Climate and soil properties jointly shape genomic variation

Partial redundancy analysis indicated that geography, climate, and soil variables collectively explained 3.5% of total genomic variation (Table 1). Climate accounted for the largest independent fraction (1.10%), followed by soil (0.45%) and geography (0.24%). Interactions among predictors accounted for the remaining explained variation, including a substantial three-way interaction (1.30%), suggesting that environmental gradients are spatially structured (Table 1).

**Table 1:**
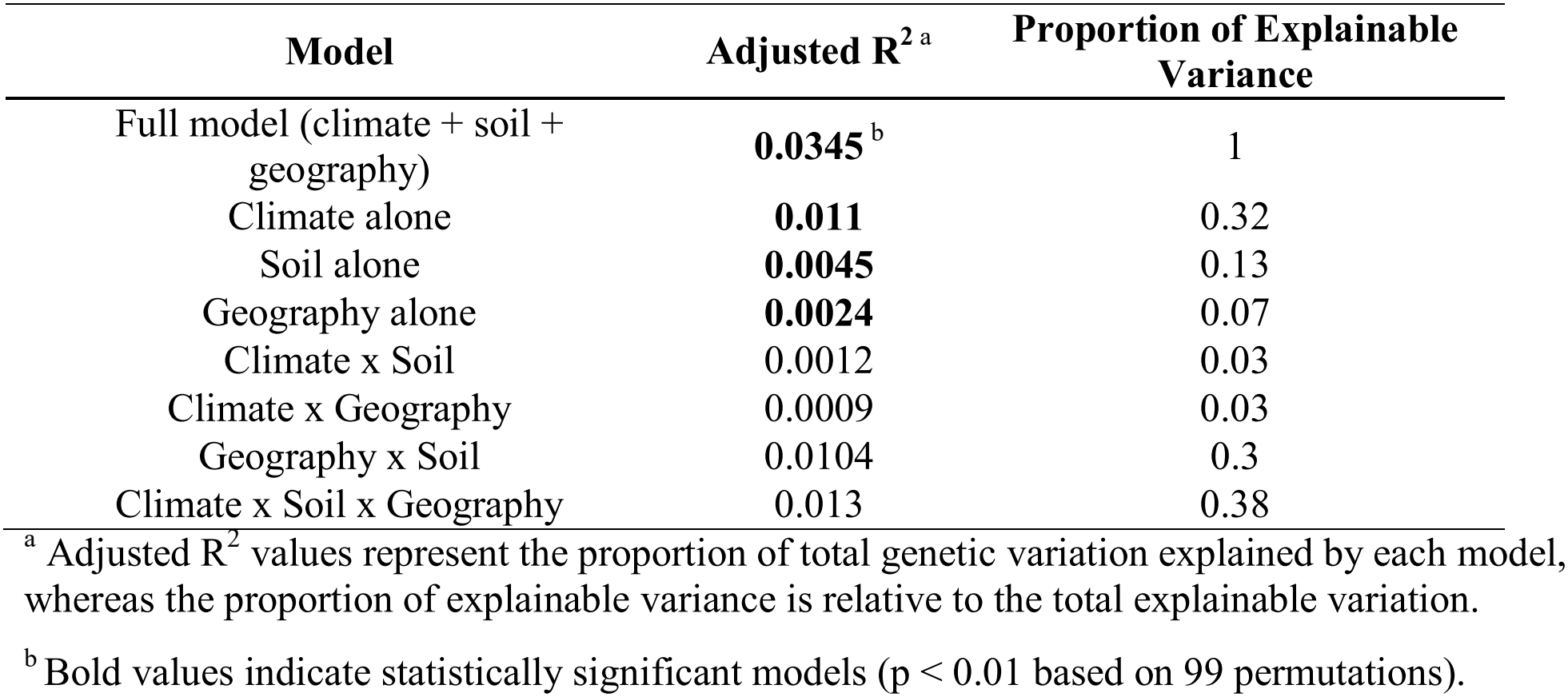
Partitioning of genetic variation in black ash populations among climate, soil, and geographic predictors, showing the unique contribution of each predictor group after controlling for the other groups and the shared contributions among predictor groups.

RDA identified environmental gradients underlying potential adaptive genetic variation. RDA1 explained 15.8% of constrained variation and was primarily associated with MAP, TD, PAS, and soil pH (Figure S9, Table S6). RDA2 explained 9.9% of constrained variation, associated with MSP, SOC, and soil nitrogen, while RDA3 explained 9.5% and was associated with MAT and CMD. Environmental gradients underlying adaptive genetic variation differentiated western from eastern populations. Western populations were associated with increased continentality, greater climate moisture deficit, and higher soil pH, whereas eastern populations were associated with increased precipitation, greater precipitation as snow, and higher relative humidity.

RDA also identified 505 candidate SNPs with loadings greater than four standard deviations from the mean of the first three RDA axes (Table S7). For each SNP, we determined which climate or soil variable was most strongly correlated. The largest number of SNPs were most strongly associated with precipitation and moisture-related variables such as MAP (n = 149), MSP (n = 82), and PAS (n = 74). Additional SNPs were associated with soil variables such as SOC (n = 34), nitrogen (n = 27), and CEC (n = 16).

### Climate variables explain the most variation in genomic composition across the landscape

Gradient forest models predicted similar spatial patterns of genomic turnover using environmentally associated SNPs or all SNPs (Figure 2, Figure S10). Across both datasets, patterns of genomic turnover followed a longitudinal gradient consistent with population genetic structure (Figure 2, Figure S11-13, Table S9-10). Turnover was primarily associated with gradients in TD and MAP, although PAS contributed across northern and maritime regions (Figure 2, Table S9). In the southeastern portion of the range, turnover was associated with MSP, soil nitrogen, and CEC.

**Figure 2:**
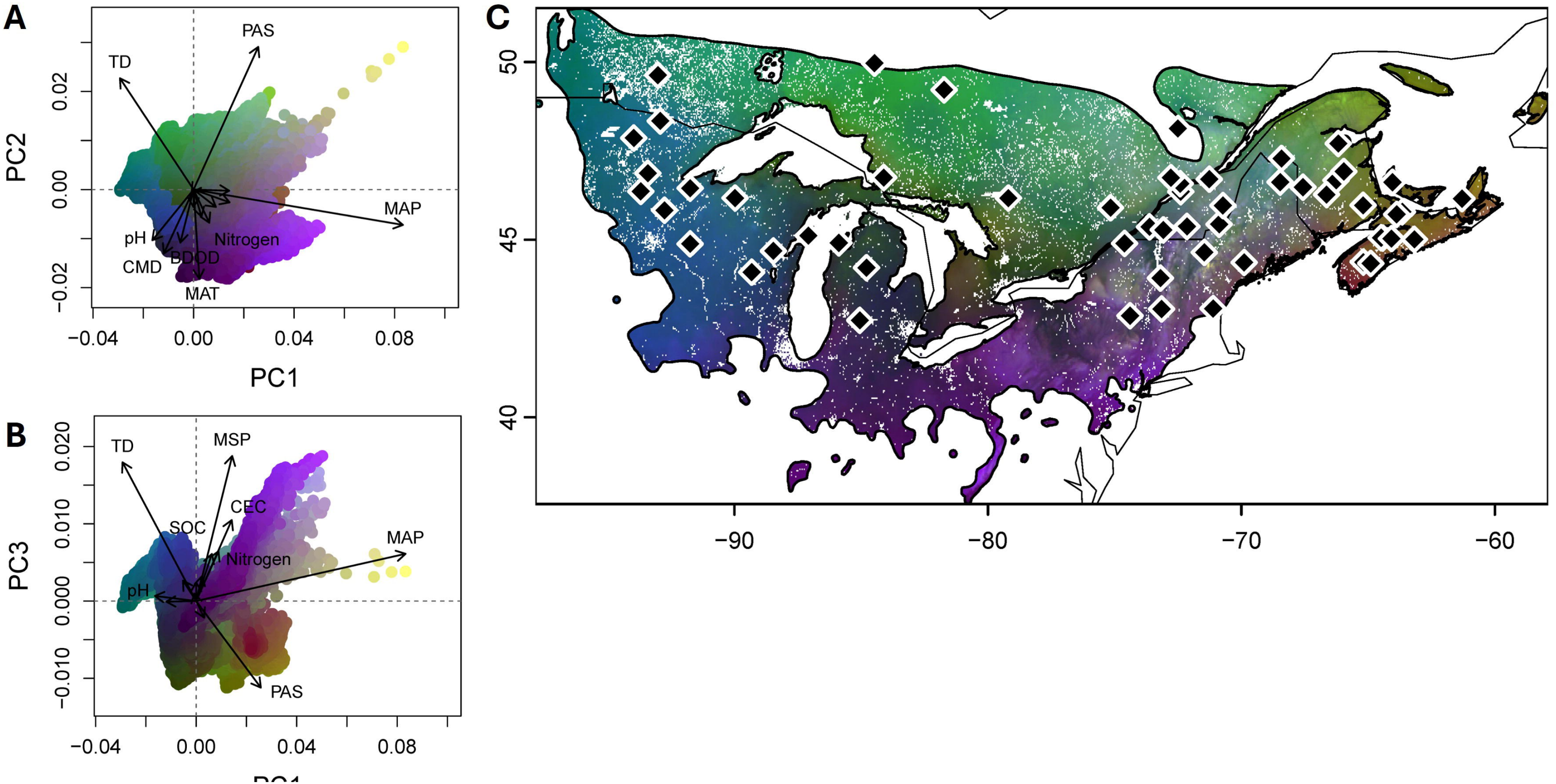
(A, B) Principal component analysis (PCA) of scaled climate and soil variables weighted by their importance in predicting genetic variation in the Gradient Forest (GF) model. The GF model was trained using 505 environmentally associated SNPs and all climate and soil predictors. Each point represents a raster cell and is colored according to its position in environmental PCA space, with the corresponding RGB colors shown in panel C. PC1 (red) was primarily associated with mean annual precipitation (MAP), PC2 (green) with precipitation as snow (PAS), and PC3 (blue) with mean summer precipitation (MSP) and continentality (TD). Only variables with the strongest loadings are labeled for clarity. (C) Map of predicted genomic turnover across the species’ range. GF predictions of genomic composition for each raster cell were summarized using the first three principal components, which were assigned to the red, green, and blue color channels, respectively. Areas with similar colors are predicted to have similar genomic composition based on contemporary climate and soil conditions, whereas differences in color indicate differences in predicted genomic composition.

Patterns of genomic turnover predicted using either climate-only or climate and soil predictors were similar, indicating that incorporating soil-associated genotype-environment associations did not substantially alter the broad pattern of genomic turnover (Figure S14-15). However, Procrustes residuals identified localized areas with increased divergence between the two predictions. In the northeastern portion of the range, inclusion of soil variables resulted in larger residuals between models (0.019) compared to the mean residual distance (0.005). This suggests inclusion of soil variables predicted large changes in genomic composition in that region relative to climate-only predictions (Figure 3C, Figure S14-15).

**Figure 3:**
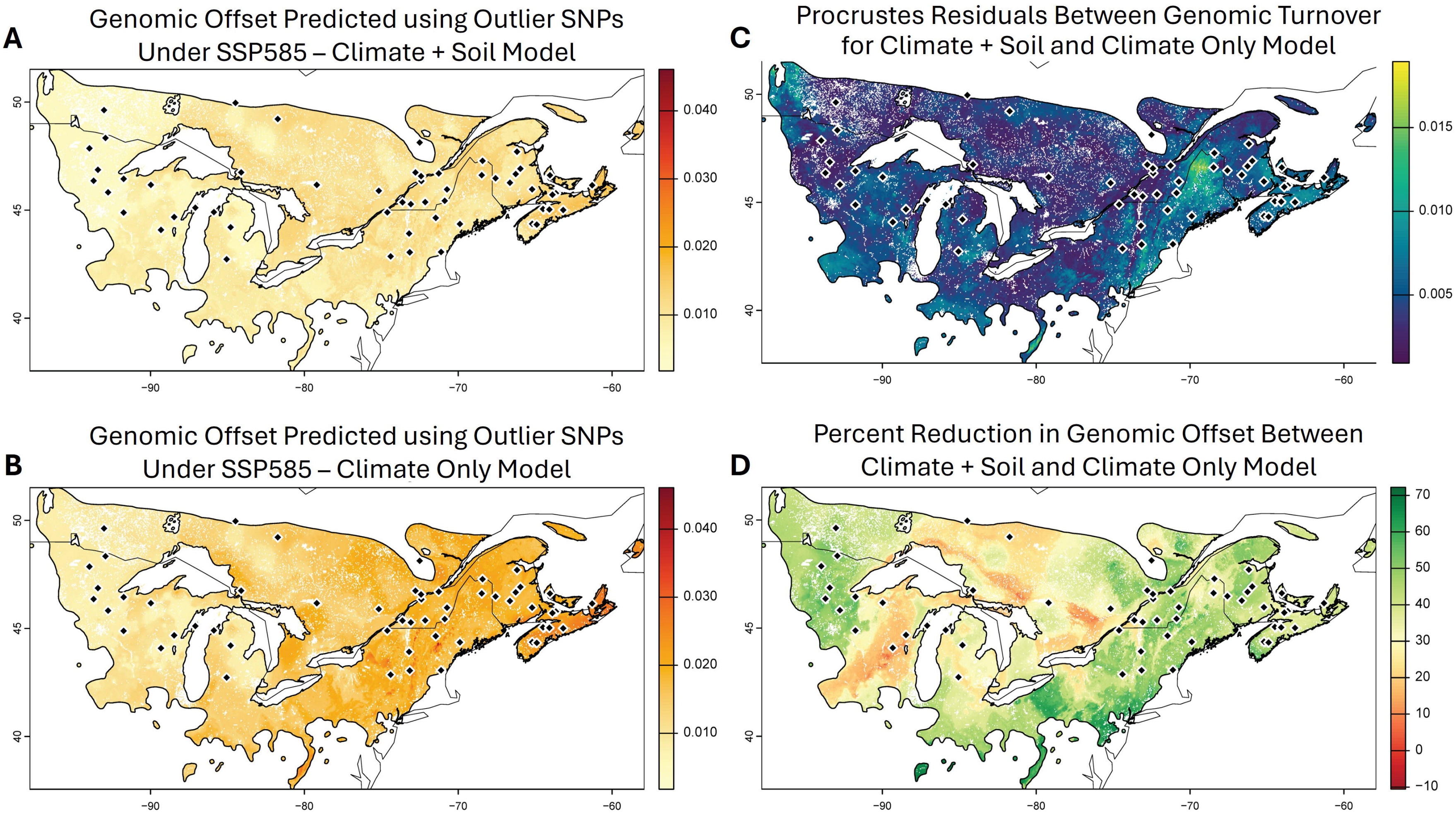
(A) Genomic offset predictions under future emissions scenario SSP585 based on 505 environmentally associated SNPs and all climate and soil variables. Each raster cell is colored by the Euclidean distance between the current genomic composition and the genomic composition predicted to be well-adapted under future conditions. Red indicates higher potential maladaptation. (B) Genomic offset predictions under future emissions scenario SSP585 based on environmentally associated SNPs and only climate variables. (C) The Procrustes residuals between the genomic turnover models created using only outlier SNPs and either climate and soil variables or climate only. Yellow areas indicate locations with greater difference in genomic turnover when soil variables are included in the gradient forest model. (D) The percent reduction in genomic offset when soil variables are included relative to the climate only model. Green areas indicate a reduction in predicted genomic offset when soil variables are included in Gradient Forest (GF) models, whereas dark red indicates an increase in predicted offset when soil variables are included.

### Eastern populations exhibit greatest genomic offset

The magnitude of projected genomic offset varied among future climate scenarios, but the geographic distribution of offset was similar across SNP datasets and predictor combinations (Figure 3A, B, Figure S16-17). Projected offset was greatest in eastern populations, particularly Nova Scotia and Newfoundland, whereas populations from more continental environments generally exhibited lower offset. Climate-only and climate and soil models produced highly correlated spatial predictions across emissions scenarios, suggesting that inclusion of soil did not modify the pattern of projected genomic offset (Table S11). However, the magnitude of genomic offset decreased when soil variables were included as predictors, especially in the western edge of the range and in the mid-Atlantic region (Figure 3D, Figure S18).

Generally, models using environmentally associated SNPs predicted increased genomic offset relative to models using all SNPs (Figures S16-17). Correlations between genomic offset estimates from these SNP datasets ranged from r = 0.585–0.758 (Table S11). In contrast, correlations between genomic offset estimates based on climate only and climate and soil models were higher (r = 0.80-0.99), regardless of the SNP dataset (Table S11). Thus, SNP dataset had a greater influence on projected genomic offset than the inclusion of soil variables in the model.

### Eastern populations exhibit greater relative population genetic vulnerability

Relative genetic vulnerability increased from west to east, with the highest scores concentrated in central Ontario and Atlantic Canada (Figure 4). These populations generally exhibited lower nucleotide diversity and effective population size, greater inbreeding, and higher genomic offset relative to western populations.

**Figure 4:**
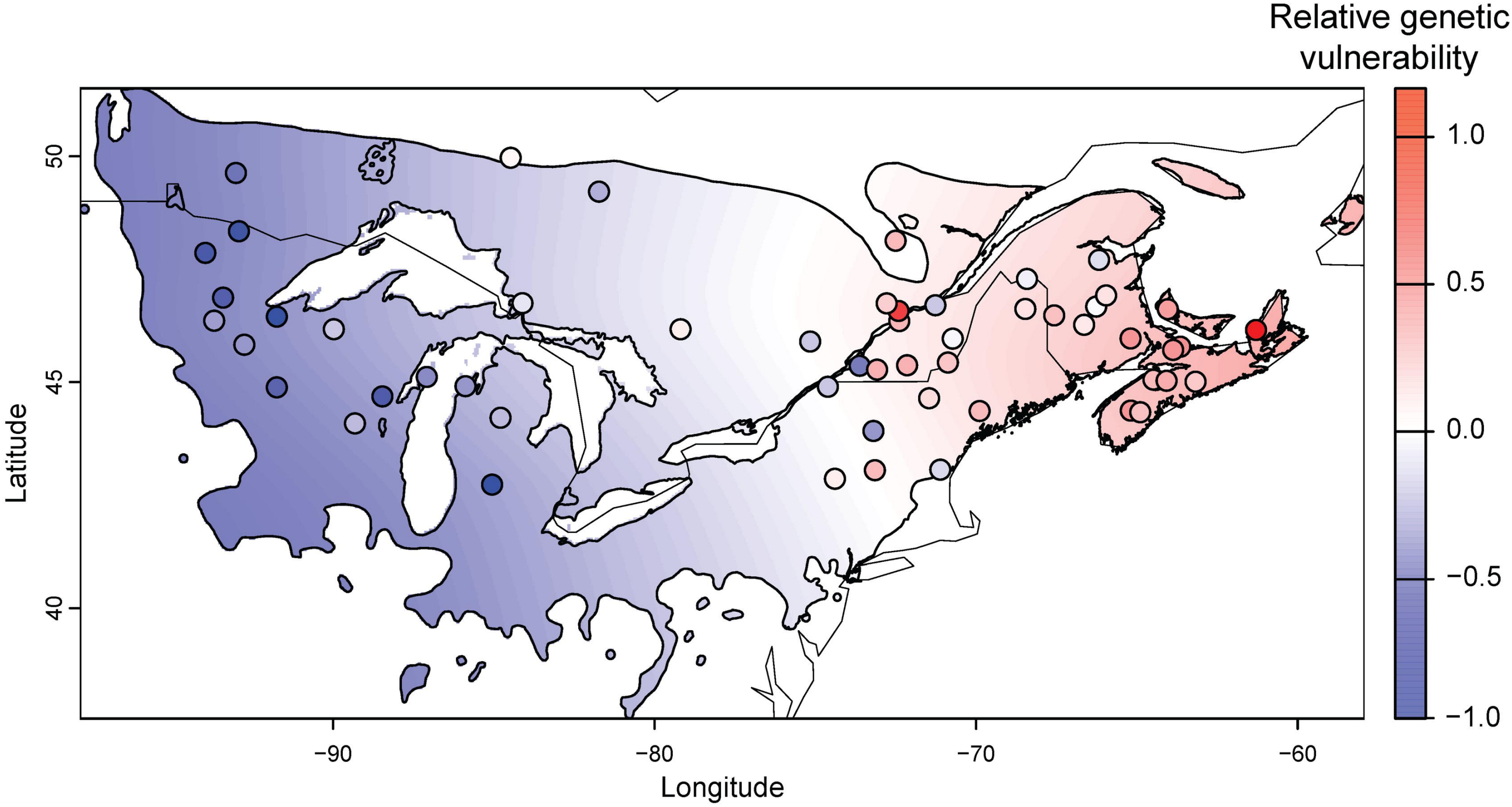
Relative population genetic vulnerability. The vulnerability index was calculated as the sum of z-score standardized inbreeding coefficient, nucleotide diversity, effective population size, and genomic offset estimated using climate and soil variables and environmentally associated SNPs under climate scenario SSP585. Populations are color-coded based on the genetic vulnerability index where red is predicted to be relatively more at risk of genetic erosion due to the cumulative impacts of low genetic variation, reduced effective population size, and high predicted maladaptation based on genomic offset measures. The gradient of relative genetic vulnerability is interpolated from the population values using thin-plate spline (TPS) interpolation (Duchon, 1976). TPS estimates a smooth surface from irregularly distributed observations while minimizing surface curvature, providing a continuous visualization of broad geographic trends without requiring an explicit spatial covariance model.

Population genetic vulnerability rankings were strongly correlated across leave-one-metric-out analyses (r = 0.80-0.86; Table S12). In general, geographic patterns of genetic vulnerability were consistent regardless of the metrics used for the calculation (Figure S19). However, individual population rankings were sensitive to metric exclusion (Table S12). Removing nucleotide diversity resulted in a mean absolute rank change of 6.04 positions, whereas removing genomic offset resulted in a mean change of 7.79 positions. Genomic offset therefore had the greatest influence on individual population vulnerability rankings, indicating that conservation priorities based solely on contemporary genetic diversity, effective population size, and inbreeding may differ from those incorporating risk associated with climate adaptation under future environmental conditions. This suggests that populations prioritized for conservation action may differ depending on which dimensions of genetic vulnerability are considered, while broad, geographic patterns of vulnerability remain consistent.

## Discussion

For widespread species experiencing range-wide decline, understanding the potential for population persistence requires identifying where populations may be particularly vulnerable to environmental change and where genetic variation to support evolutionary responses to that change may be limited. We demonstrate that pairing population genetic summary statistics with genotype-environment associations above- and below-ground may identify populations and regions more vulnerable to genetic erosion to prioritize conservation action. Widespread black ash populations exhibited limited genetic differentiation among populations. However, above- and below-ground environment associations suggest that selection is influencing genetic variation. Including soil properties revealed regional differences in predictions of genomic turnover in the Northeast, demonstrating that climate-only models may overlook fine-scale environmental heterogeneity relevant to adaptive species management. Eastern maritime populations consistently exhibited the greatest projected genomic offset and had lower genetic diversity and effective population sizes relative to central and western populations, suggesting reduced evolutionary potential. Integrating environmental associations with population genetic metrics identified populations where reduced genetic variation coincided with greater projected environmental mismatch. For a widespread species facing demographic decline, this population vulnerability index provided a framework to prioritize populations for conservation action.

### Genetic variation is structured longitudinally across the species range

Black ash exhibited weak genomic differentiation and longitudinal genetic structure from west to east (Figure 1). Population genetic structure and diversity were consistent with an abundant-center model, with increased genetic diversity and effective population size among central populations relative to those at the periphery (Eckert et al., 2008; Lawton, 1993). However, estimates of effective population size were low (N_e_ < 500) across populations, suggesting that most populations may have limited capacity to retain genetic variation over generations (Braude & Low, 2010). Despite limited genetic differentiation, populations exhibited moderate observed heterozygosity (0.177-0.191) and low inbreeding coefficients (−0.045-0.094), consistent with patterns of within-population genetic diversity reported for other outcrossing, wind-pollinated tree species, including *Picea glauca* (Hornoy et al., 2015)*, Populus balsamifera* (Keller et al., 2010)*, Fraxinus latifolia* (Melton et al., 2025), *Pinus monticola,* and *P. strobus* (Nadeau et al., 2015).

The longitudinal structure and west-to-east decline in nucleotide diversity may reflect the unique phylogeographic history of black ash. Black ash is phylogenetically disjunct from other North American ash species and is most closely related to Manchurian ash (*F. mandschurica* Rupr.). Black ash is hypothesized to have diverged from a black and Manchurian ash common ancestor ∼18 mya and recolonized North America via the Bering land bridge (Hinsinger et al., 2013). The observed decline in nucleotide diversity from west to east is consistent with serial founder events during range expansion from western populations (Bradburd et al., 2018; Meirmans, 2012; Wright, 1943). Across populations, Tajima’s D was generally negative or near zero (Table S4). Negative values may reflect population expansion following historical contractions associated with the last glacial maxima, although purifying selection and other demographic processes can generate similar patterns (Aris-Brosou & Excoffier, 1996; Tajima, 1989).

### Genetic variation is explained by geography, climate, and soil property gradients

Despite limited population differentiation, above- and below-ground environmental gradients explained a portion of the range-wide genetic variation. Climate and soil gradients combined with geography explain 3.5% of the total genomic variation (Table 1), a relatively small proportion compared to estimates reported for other tree species, including *Pinus sylvestris* (Bruxaux et al., 2024)*, Fagus sylvatica* (Capblancq et al., 2020)*, Picea rubens* (Capblancq et al., 2023)*, Alnus glutinosa* (De Kort et al., 2014), *Quercus tomentella* (Mead et al., 2024), and *Fraxinus latifolia* (Melton et al., 2025). This relatively weak environmental signal may reflect shared ancestry, recent population divergence, and ongoing gene flow among populations (Rellstab et al., 2015). It may also reflect the limited genomic coverage achieved in this study (∼2.5% of the reference genome), which could constrain our ability to detect finer-scale patterns of adaptive variation. Nevertheless, weak genome-wide signals do not preclude the possibility of adaptation at particular loci contributing to quantitative trait differentiation, which may be influenced by many loci of small effect (Savolainen et al., 2007). Indeed, climate-associated variation in seed traits and early seedling performance in black ash suggests that phenotypic differences result from relatively limited genome-wide differentiation (LoPiccolo et al., 2026).

Moisture-related variables were the strongest predictors of genomic variation, differentiating populations occupying continental environments in Minnesota and western Ontario from maritime populations in Nova Scotia and Newfoundland (Figure S9, Table S8). This pattern aligns with the species’ association with moist and seasonally flooded habitats where hydrologic conditions influence seedling establishment, growth, and survival (Springer & Dech, 2021; Tardif et al., 1994; Wotherspoon et al., 2026). These climatic gradients were also associated with variation in seed morphology and early seedling performance, suggesting that water-availability may underly both phenotypic and genomic variation across the species’ range (LoPiccolo et al., 2026).

Climate variables explained the largest portion of genetic variation, although soil variables accounted for additional variation (Table 1). Soil organic carbon, pH, nitrogen content, and cation exchange capacity contributed to differentiation among populations in southern Quebec, Vermont, and New Hampshire (Figure S4), near the transition between the Canadian Shield and Appalachian geologic regions. Differences in bedrock geology and glacial parent materials across this boundary generate fine-scale variation in soil properties (Indares, 2025). This may be particularly relevant to black ash, which occupies nutrient-rich swamps alongside drier sites (Costanza et al., 2017; Siegert et al., 2023). These habitats can differ substantially in soil chemistry, nutrient availability, and water-holding capacity, potentially imposing selection not captured by climate factors alone (Milly, 1994). Thus, soil variables provided an added environmental context to explain the genetic structure of black ash populations rangewide.

### Incorporating soil variables into gradient forest models changes predictions of genomic composition

Incorporating both climate and soil predictors into GF models produced patterns of genomic turnover that differed from climate-only predictions, particularly in the northeastern portion of the range (Figure 3C). This suggests including below-ground environmental factors reveals fine-scale patterns of genomic variation not captured by climate predictors alone (Macel et al., 2007).

Similar patterns have been observed with species distribution models, where soil variables reveal additional environmental heterogeneity that can impact projections of a species’ niche (Beauregard & De Blois, 2014; Ni & Vellend, 2024; Zettlemoyer, 2024). Although future soil conditions could not be projected, differences in predicted genomic turnover between climate-only and climate and soil models demonstrate that the inclusion of below-ground environmental variables can alter projections of genotype-environment relationships. Developing spatially explicit projections of future soil conditions across broad geographic scales will be needed to characterize how changes in below-ground environments interact with above-ground climates in the future to predict future genomic composition and offset.

### Eastern populations have projected high population genetic vulnerability relative to central and western populations

Across all SNP datasets, predictor combinations, and climate scenarios, populations in the eastern portion of the range, particularly those in Nova Scotia and Newfoundland, consistently exhibited the greatest projected genomic offset (Figure 3). These populations occupy relatively distinct environments characterized by high precipitation, low continentality, and greater precipitation as snow, variables that were also important predictors in the GF models (Table S8). Peripheral populations often exhibit greater projected offset than populations in more central portions of the range (Archambeau et al., 2023; Fitzpatrick et al., 2021; Melton et al., 2025; Verrico et al., 2026). This pattern is consistent with the abundant-center model, which predicts greater genetic diversity and connectivity in central populations, whereas peripheral populations experience more marginal climates, reduced genetic variation, and greater impact of genetic drift (Eckert et al., 2008; García-Ramos & Kirkpatrick, 1997). However, genetic swamping, drift, and isolation at range peripheries may weaken the assumed relationship between GEAs and local adaptation, potentially leading to an overestimate of offset underscoring the fact that projected offset is not a direct measure of maladaptation or adaptive capacity (Lind & Lotterhos, 2024, 2025; Lotterhos, 2024).

Eastern populations also exhibited reduced genetic diversity and smaller effective population sizes overall (Figure 4), suggesting the populations predicted to experience greater disruption of genotype-environment relationships may also have less standing genetic variation to support evolutionary responses. This distinction is important because genomic offset alone does not capture the demographic and genetic conditions that may constrain evolutionary responses, while contemporary population genetic statistics alone do not incorporate estimates of environmental match or mismatch. For smaller populations, increased genetic drift can exacerbate the loss of genetic diversity and increase inbreeding, constraining evolutionary potential (Forester et al., 2022; Razgour et al., 2018, 2019). Eastern populations should therefore be prioritized for ex situ conservation to preserve genetic diversity while these populations persist on the landscape. Genetic variation within these populations may also be valuable for assisted gene flow programs as suitable climates shift northward. However, common garden experiments are needed to assess adaptive trait differences and identify suitable source populations for climate-informed species management (Aitken & Bemmels, 2016).

For widespread species facing dramatic decline, integrating projected genomic offset with population genetic statistics can help prioritize conservation and management interventions (Barratt et al., 2024; Razgour et al., 2018). Although the vulnerability index used here does not directly quantify adaptive capacity, demographic decline, or extinction risk, it identifies populations and regions in which multiple indicators of potential vulnerability coincide. For black ash, our findings highlight the Canadian Maritimes as a region to prioritize for conservation action. Ex situ seed banking will help preserve genetic variation within these populations for use in breeding and restoration initiatives, while in situ habitat preservation will be important for maintaining population evolutionary potential on the landscape. More broadly, this study demonstrates the value of integrating genotype-environment associations based on above- and below-ground environmental predictors with population genetic metrics to identify regional conservation priorities and guide climate-informed restoration strategies for widespread forest tree species at risk.

## Acknowledgements

Funding for this project is provided by The Nature Conservancy Tree Species in Peril Project and The Schatz Center for Tree Molecular Genetics. We thank the Institute of Integrative Biology & Systems at University of Laval for assistance with library preparation, and Jill Wegrzyn and University of Connecticut for assistance with sequencing. We thank Adventure Scientists, Nate Siegert, Tyler Everett, Kristopher Williams, Sarah Meisner, and many volunteers for providing black ash samples. We also thank the state and federal agencies across the US that facilitated research collections and provided sampling permits. We are grateful to the National Tree Seed Centre (Natural Resources Canada, NRCan), the Canadian Forest Service teams (NRCan, GLFC, LFC, AFC), Parks Canada, Kahnawà:ke Environment Protection Office, Nova Scotia Department of Natural Resources, Mi’kmaq Confederacy of PEI, and Ministry of Natural Resources (Ontario) for providing black ash leaf samples. Finaly, we appreciate the members of the Hamilton lab for their questions, discussion, and feedback, which helped shape the direction of this work.

## Author Contributions

KL led data collection, research design, data analysis and interpretation, and manuscript writing. LT contributed to data collection and manuscript writing. ZS and MS contributed to genomic resources used in this study and manuscript writing. NI provided project guidance as a member of the grant advisory board and contributed to manuscript writing. JAH contributed to data collection, research design, data analysis and interpretation, and manuscript writing.

## Use of Artificial Intelligence

AI tools (specifically ChatGPT) were used only to assist with rephrasing text and formatting code. All scientific content, analysis, and conclusions were generated and verified by the authors.

## Data Availability

Demultiplexed sequence data are to be uploaded to the National Centre for Biotechnology Information database and made publicly available upon acceptance of the manuscript. All data and scripts associated with this paper will be made available on GitHub.

## Supplementary Information

The following information is available in the supplementary material:

Supplementary Note 1. Modified Macherey-Nagel NucleoSpin Plant II DNA Extraction Kit Protocol

Supplementary Note 2. ddRADseq Library Preparation

Table S1. Metadata for all populations sequenced as part of this study. The total number of individuals is the number of samples that were initially sent for ddRAD sequencing. The retained number of individuals are those that remained after quality filtering.

Table S2. Detailed breakdown of the number of individuals, populations, data input type, and software used for each analysis.

Table S3. Pearson correlation coefficients between all population genetics statistics used to calculate relative population genetic vulnerability.

Table S4. Population summary statistics for 57 black ash populations containing at least 4 individuals. Population mean expected heterozygosity (H_e_), observed heterozygosity (H_o_), inbreeding coefficient (F_IS_), nucleotide diversity (π), and Tajima’s D were estimated via ANGSD using posterior genotype probabilities and genotype likelihoods. As observed heterozygosity was calculated at the individual level and averaged to get the population mean, the standard deviation per population is reported in brackets. Effective population size (N_e_) was estimated from genotype calls derived from genotype probabilities.

Table S5. RDA loadings for the full model evaluating the contributions of climate, soil, and geography to genetic variation. Latitude (lon), latitude (lat), and elevation (elev) were calculated for the center of each sampled population. Climate averages were extracted for the period 1961-1990 from ClimateNA. Soil variables were extracted from SoilGrids at a depth of 0-5cm.

Table S6. RDA loadings for the genotype-environment association model including all soil and climate variables used to identify environmentally associated SNPs. Climate averages were extracted for the period 1961-1990 from ClimateNA. Soil variables were extracted from SoilGrids at a depth of 0-5cm.

Table S7. The number of outlier SNPs ±4SD on the first 3 RDA axes. For each SNP, we assigned the environmental variable with the strongest association. Climate averages were extracted for the period 1961-1990 from ClimateNA. Soil variables were extracted from SoilGrids at a depth of 0-5cm.

Table S8. Gradient forest (GF) model variable importance (R2) for the 6 models evaluated. GF models were constructed using either all loci or environmental associated SNPs. For each SNP set, climate and soil, climate-only, and soil-only predictors were used to create separate GF models. Climate averages were extracted for the period 1961-1990 from ClimateNA. Soil variables were extracted from SoilGrids at a depth of 0-5cm.

Table S9. Loadings from the principal component analysis (PCA) of predicted genomic composition used to project gradient forest (GF) predictions and assign RGB color values to raster cells, allowing spatial patterns of genomic turnover to be visualized. The GF model was fitted using outlier SNPs as genetic data and both climate and soil variables as environmental predictors. Climate averages were extracted for the period 1961-1990 from ClimateNA. Soil variables were extracted from SoilGrids at a depth of 0-5cm.

Table S10. Loadings from the principal component analysis (PCA) of predicted genomic composition used to project gradient forest (GF) predictions and assign RGB color values to raster cells, allowing spatial patterns of genomic turnover to be visualized. The GF model was fitted using all SNPs as genetic data and both climate and soil variables as environmental predictors.

Table S11. Pearson correlation coefficients between genomic offset predictions. The details of which SNP set, predictor variables, and climate scenario were used to create the gradient forest and subsequent genomic offset predictions.

Table S12. Results of the leave one out sensitivity analysis. For each model, we calculated the Pearson correlation coefficient between the population vulnerability rank from the full model and the reduced model. We also calculated the mean number of places a population changed in the vulnerability ranking as well as the maximum number of ranks changed.

Figure S1. Pearson correlation coefficients between each of the 13 soil variables from SoilGrids across the 6 depth intervals (Poggio et al., 2021). Soil variables included are (A) bulk density (B) cation exchange capacity, (C) coarse fragments, (D) clay content, (E) nitrogen content, (F) organic carbon density, (G) pH, (H) sand content, (I) silt content, (J) soil organic carbon, (K) volumetric water content at 10kPa, (L) volumetric water content at 33kPa, and (M) volumetric water content at 1500kPa.

Figure S2. Pearson correlation coefficients between the 25 annual average climate variables for 1961-1990 obtained from ClimateNA (Wang et al., 2016). Variables include mean warmest month temperature (MWMT), mean coldest month temperature (MCMT), continentality (TD), mean annual precipitation (MAP), mean summer precipitation (MSP), annual heat-moisture index (AHM), summer heat-moisture index (SHM), degree days below 0°C (DD_0), degree days above 5 °C (DD5), degree days below 18°C (DD_18), degree days above 18°C (DD18), number of frost free days (NFFD), beginning of frost free period (bFFP), end of frost free period (eFFP), length of frost free period (FFP), precipitation as snow (PAS), extreme minimum temperature (EMT), extreme maximum temperature (EXT), mean annual solar radiation (MAR), Hargreaves reference evapotranspiration (Eref), Hargreaves climatic moisture deficit (CMD), relative humidity (RH), Hogg’s climate moisture index (CMI), degree days above 10°C and below 40°C (DD1040).

Figure S3. Pearson correlation coefficients between the 13 soil variables obtained from SoilGrids at each of the sixth depth intervals, (A) 0-5cm, (B) 5-15cm, (C) 15-30cm, (D) 30-60cm, (E) 60-100cm, and (F) 100-200cm. Soil variables include cation exchange capacity (CEC), coarse fragments (CFVO), clay content (Clay), nitrogen content (N), organic carbon density (OCd), pH, sand content (Sand), silt content (Silt) soil organic carbon (SOC), volumetric water content at 10kPa (VWC10), volumetric water content at 33kPa (VWC33), and volumetric water content at 1500kPa (VWC1500).

Figure S4. Principal component analysis of annual climatic variables averaged for each location from 1961-1990 retrieved from ClimateNA (Wang et al., 2016) and soil variables retrieved from SoilGrids (Poggio et al., 2021) at 1km resolution. The larger dark grey points represent climate for the 57 population centroids, and the light grey points represent all sampled individuals (n = 716). Variables with a correlation > |0.75| were removed to reduce collinearity. Retained variables are mean annual temperature (MAT, °C), mean annual precipitation (MAP, mm), continentality (TD, °C), mean summer precipitation (MSP, mm), Hargreaves climate moisture deficit (CMD, mm), precipitation as snow (PAS, mm), relative humidity (RH, %), bulk density (bdod, cg/cm3), cation exchange capacity (cec, mmol/kg), nitrogen content (nitrogen, cg/kg), soil organic carbon (soc, dg/kg), pH (pH, pH*10), sand content (sand, g/kg), and volumetric water content at 1500kPa (wv1500, 10-3cm3cm-3).

Figure S5. Conceptual framework showing the different combinations of SNP sets, environmental predictors, and climate change scenarios used in gradient forest models. To build models of genomic turnover, we used all combinations of SNP sets (2) and predictor sets (3) for a total of 6 models. To predict genomic offset under future climate scenarios, we used 2 SNP sets, 2 predictor sets, and 3 climate scenarios for a total of 12 offset models. The soil-only gradient forest model was not used to estimate genomic offset because future soil conditions were unavailable.

Figure S6. Histograms showing the distribution of population genetics summary statistics across the 57 sampled populations (n = 642) for (A) nucleotide diversity, (B) effective population size, (C) inbreeding coefficient, and (D) genomic offset.

Figure S7. Population summary statistics for 57 black ash populations containing at least 4 individuals. Populations are ordered from west to east by longitude. Metrics include (A) expected heterozygosity, (B) observed heterozygosity, (C) inbreeding coefficient (FIS), (D) nucleotide diversity (π), (E) effective population size (Ne), and (F) Tajima’s D. Each point represents an individual population, and dashed horizontal lines indicate the mean across populations.

Figure S8. Linear regression between population longitude and nucleotide diversity for the 57 sampled populations (n = 642). Each point represents the mean value for one population. The solid blue line represents the fitted linear regression, and the shaded area is the 95% confidence interval.

Figure S9. Redundancy analysis was performed to assess associations between climate and soil variables with genomic variation for 57 populations. The direction and length of each arrow correspond with the strength of prediction (loading) along each RDA axis. RDA1 describes 15.8% of explainable variance is driven by mean annual precipitation (MAP), continentality (TD) and pH. RDA2 explains 9.9% of genomic variation and is driven primarily by mean summer precipitation (MSP), soil organic carbon (SOC), and nitrogen.

Figure S10. Mapped pairwise comparisons of predicted patterns of spatial turnover in genetic composition from GF models fit to environmental associated SNPS or all SNPS using (A) climate and soil variables, (b) only climate variables, or (C) only soil variables. Each raster cell is colored by the Procrustes residuals for the model comparison, with lighter shading indicating greater differences in predicted geographic patterns between the models.

Figure S11. (A,B) Principal component analysis (PCA) of scaled climate and soil variables weighted by their importance in predicting genetic variation in the GF model. Each point represents a raster cell and is colored according to its position in environmental PCA space, with the corresponding RGB colors shown in panel C. The GF model displayed here was created using all SNPs and all climate and soil variables. (C) Map of genetic turnover predicted by gradient forest for all SNPs. GF predictions of genomic composition for each raster cell were summarized using the first three principal components, which were assigned to the red, green, and blue color channels, respectively. Areas with similar colors are predicted to have similar genomic composition based on contemporary climate and soil conditions, whereas differences in color indicate differences in predicted genomic composition.

Figure S12. (A,B) Principal component analysis (PCA) of scaled climate variables weighted by their importance in predicting genetic variation in the GF model. Each point represents a raster cell and is colored according to its position in environmental PCA space, with the corresponding RGB colors shown in panel C. The GF model displayed here was created using environmentally associated SNPs and only climate variables. (C) Map of genetic turnover predicted by gradient forest for all SNPs. GF predictions of genomic composition for each raster cell were summarized using the first three principal components, which were assigned to the red, green, and blue color channels, respectively. Areas with similar colors are predicted to have similar genomic composition based on contemporary climate conditions, whereas differences in color indicate differences in predicted genomic composition.

Figure S13. (A,B)) Principal component analysis (PCA) of scaled climate variables weighted by their importance in predicting genetic variation in the GF model. Each point represents a raster cell and is colored according to its position in environmental PCA space, with the corresponding RGB colors shown in panel C. The GF model displayed here was created using all SNPs and only climate variables. (C) Map of genetic turnover predicted by gradient forest for all SNPs. GF predictions of genomic composition for each raster cell were summarized using the first three principal components, which were assigned to the red, green, and blue color channels, respectively. Areas with similar colors are predicted to have similar genomic composition based on contemporary climate conditions, whereas differences in color indicate differences in predicted genomic composition.

Figure S14. Mapped pairwise comparisons of predicted patterns of spatial turnover in genetic composition from GF models fit to environmentally associated SNPS comparing (A) climate and soil variables to climate only, (b) climate and soil variables to soil only, or (C) climate only variables to soil only. Each raster cell is colored by the Procrustes residuals for the model comparison, with lighter shading indicating greater differences in predicted geographic patterns between the models.

Figure S15. Mapped pairwise comparisons of predicted patterns of spatial turnover in genetic composition from GF models fit to all SNPS comparing (A) climate and soil variables to climate only, (b) climate and soil variables to soil only, or (C) climate only variables to soil only. Each raster cell is colored by the Procrustes residuals for the model comparison, with lighter shading indicating greater differences in predicted geographic patterns between the models.

Figure S16. Genomic offset predictions under future emissions scenarios SSP245 (A,D), SSP370 (B,E), and SSP585 (C,F) based on environmentally SNPs. Each raster cell is colored by the Euclidean distance between the current genomic composition and the genomic composition predicted to be well-adapted under future conditions. Red indicates higher potential maladaptation. Offset estimates in panels A, B, and C were created using climate and soil variables as input, while offsets in panels D, E, and F, were created using only climate data.

Figure S17. Genomic offset predictions under future emissions scenarios SSP245 (A,D), SSP370 (B,E), and SSP585 (C,F) based on all SNPs. Each raster cell is colored by the Euclidean distance between the current genomic composition and the genomic composition predicted to be well-adapted under future conditions. Red indicates higher potential maladaptation. Offset estimates in panels A, B, and C were created using climate and soil variables as input, while offsets in panels D, E, and F, were created using only climate data.

Figure S18. The percent reduction in genomic offset between the predictions in made using either climate and soil data or only climate data under SSP245 (A), SSP370 (B), and SSP585 (C). Green areas indicate a reduction in predicted genomic offset when soil variables are included in GF models, whereas dark red indicates an increase in predicted offset when soil variables are included.

Figure S19. Sensitivity of relative genetic vulnerability patterns to individual components of the vulnerability index. Population-level genetic vulnerability was calculated by summing z-score-standardized metrics of inbreeding coefficient, nucleotide diversity, effective population size, and genomic offset predicted using climate and soil variables under the SSP5-8.5 emissions scenario. Each panel shows the vulnerability index recalculated after excluding one metric: (A) nucleotide diversity, (B) Effective population size, (C) inbreeding coefficient, and (D) genomic offset. Red indicates populations with relatively higher genetic vulnerability, reflecting the combined effects of reduced genetic variation, smaller effective population size, increased inbreeding, and greater predicted maladaptation, as represented by the metrics included in each index. Continuous surfaces were generated using thin-plate spline (TPS) interpolation (Duchon, 1976), which estimates a smooth surface from spatially distributed population values to visualize broad geographic patterns in relative genetic vulnerability.

