## Supplemental Notes for "Environment associations and genetic diversity reveal vulnerability to global change for a widespread tree species at risk"

**Supplementary Note 1**: Modified Macherey-Nagel NucleoSpin Plant II DNA Extraction Kit Protocol

To decrease the presence of secondary compounds, we modified the Macherey-Nagel NucleoSpin Plant II DNA Extraction Kit protocol to include 250µl of both lysis buffer PL1 and PL2 during cell lysis and increased the initial lysis incubation from 15min to 75min, while vortexing every 15 minutes. To ensure all buffers were removed during the wash steps, we added a 10min incubation at 60°C with 300ul of PC binding buffer, followed by a 10min incubation at 60°C with 400ul of PW1 wash buffer.

**Supplementary Note 2**: ddRADseq Library Preparation

For each sample, 200ng of genomic DNA was digested with EcoRI and MseI in CutSmart buffer (NEB, Inc.). The use of a methylation sensitive enzyme such as EcoRI reduces the amount of repetitive non-coding DNA that is amplified as it fails to cut heavily methylated regions (Melton et al., 2025; Parchman et al., 2012). T4 ligase (NEB, Inc.) was then used to ligate unique barcoded adapters to the EcoRI cut sites and Illumina adapters to MseI cut sites. To avoid multimers at the 3’ end, the MseI adapter used was a ‘Y’ adapter. Ligation products were concentrated using QiaQuick PCR purification columns prior to size selection and concentrated libraries were then size selected for DNA fragments between 300-500bp using the Blue Pippin system (Sage Science).
