## Supplemental Figures for "Environment associations and genetic diversity reveal vulnerability to global change for a widespread tree species at risk"

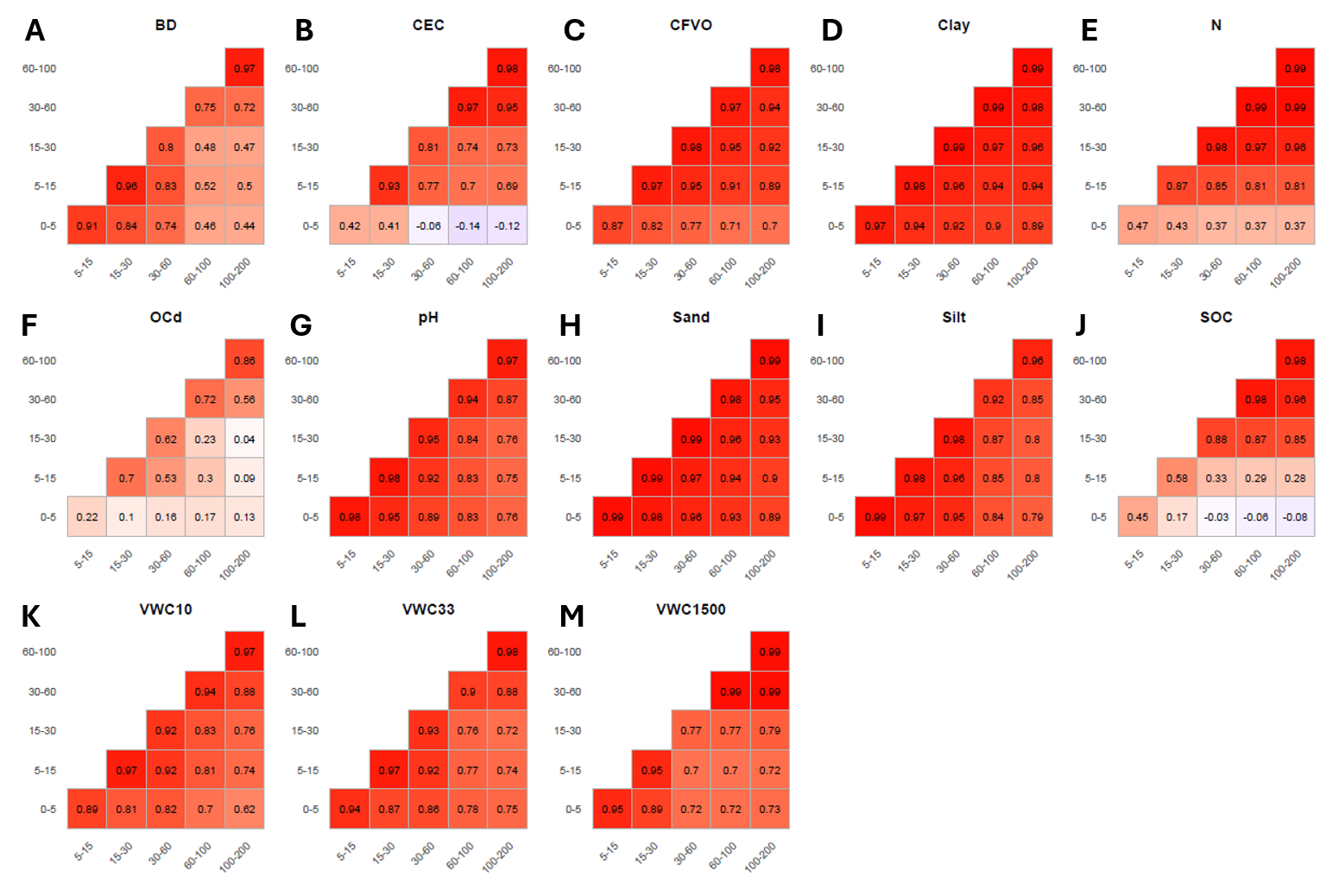
**Figure S1**: Pearson correlation coefficients between each of the 13 soil variables from SoilGrids across the 6 depth intervals (Poggio et al., 2021). Soil variables included are (A) bulk density (B) cation exchange capacity, (C) coarse fragments, (D) clay content, (E) nitrogen content, (F) organic carbon density, (G) pH, (H) sand content, (I) silt content, (J) soil organic carbon, (K) volumetric water content at 10kPa, (L) volumetric water content at 33kPa, and (M) volumetric water content at 1500kPa.

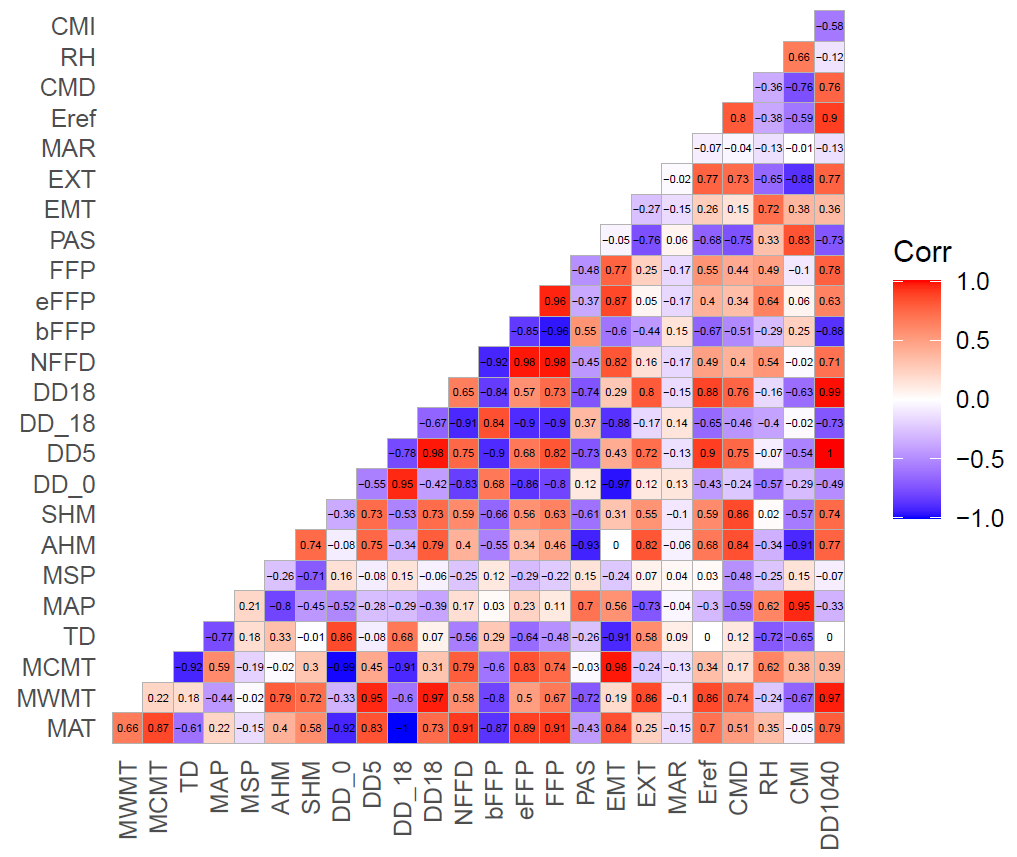

**Figure S2:** Pearson correlation coefficients between the 25 annual average climate variables for 1961-1990 obtained from ClimateNA (Wang et al., 2016). Variables include mean warmest month temperature (MWMT), mean coldest month temperature (MCMT), continentality (TD), mean annual precipitation (MAP), mean summer precipitation (MSP), annual heat-moisture index (AHM), summer heat-moisture index (SHM), degree days below 0°C (DD_0), degree days above 5 °C (DD5), degree days below 18°C (DD_18), degree days above 18°C (DD18), number of frost free days (NFFD), beginning of frost free period (bFFP), end of frost free period (eFFP), length of frost free period (FFP), precipitation as snow (PAS), extreme minimum temperature (EMT), extreme maximum temperature (EXT), mean annual solar radiation (MAR), Hargreaves reference evapotranspiration (Eref), Hargreaves climatic moisture deficit (CMD), relative humidity (RH), Hogg’s climate moisture index (CMI), degree days above 10°C and below 40°C (DD1040).

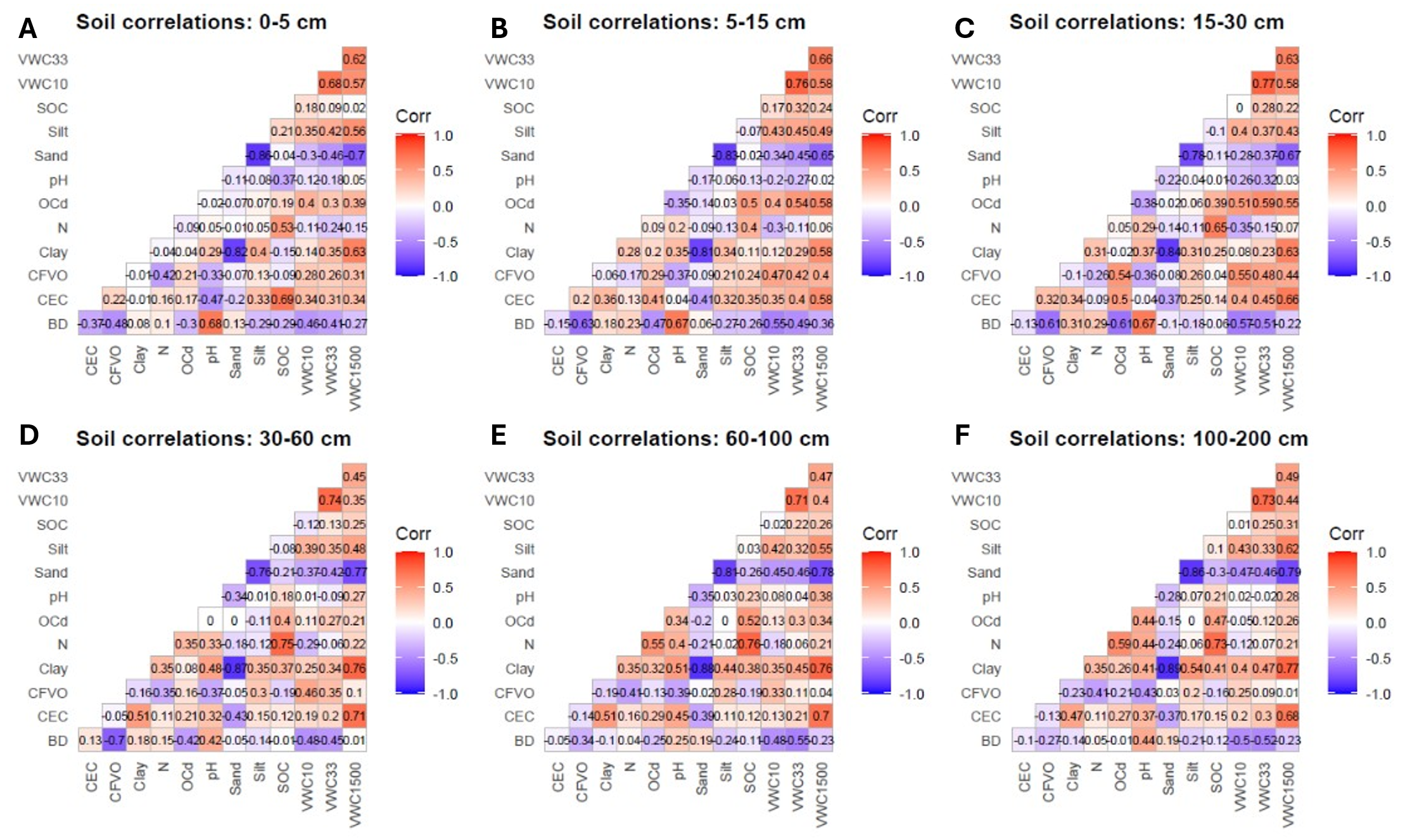

**Figure S3:** Pearson correlation coefficients between the 13 soil variables obtained from SoilGrids at each of the sixth depth intervals, (A) 0-5cm, (B) 5-15cm, (C) 15-30cm, (D) 30-60cm, (E) 60-100cm, and (F) 100-200cm. Soil variables include cation exchange capacity (CEC), coarse fragments (CFVO), clay content (Clay), nitrogen content (N), organic carbon density (OCd), pH, sand content (Sand), silt content (Silt) soil organic carbon (SOC), volumetric water content at 10kPa (VWC10), volumetric water content at 33kPa (VWC33), and volumetric water content at 1500kPa (VWC1500).

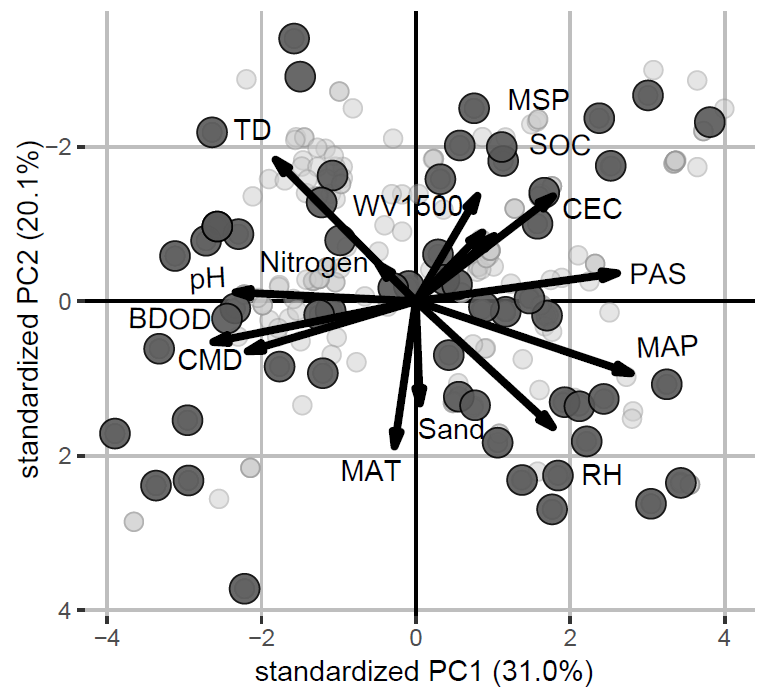

**Figure S4:** Principal component analysis of annual climatic variables averaged for each location from 1961-1990 retrieved from ClimateNA (Wang et al., 2016) and soil variables retrieved from SoilGrids (Poggio et al., 2021) at 1km resolution. The larger dark grey points represent climate for the 57 population centroids, and the light grey points represent all sampled individuals (n = 716). Variables with a correlation > |0.75| were removed to reduce collinearity. Retained variables are mean annual temperature (MAT, °C), mean annual precipitation (MAP, mm), continentality (TD, °C), mean summer precipitation (MSP, mm), Hargreaves climate moisture deficit (CMD, mm), precipitation as snow (PAS, mm), relative humidity (RH, %), bulk density (bdod, cg/cm^3^), cation exchange capacity (cec, mmol/kg), nitrogen content (nitrogen, cg/kg), soil organic carbon (soc, dg/kg), pH (pH, pH*10), sand content (sand, g/kg), and volumetric water content at 1500kPa (wv1500, 10^-3^cm^3^cm^-3^).

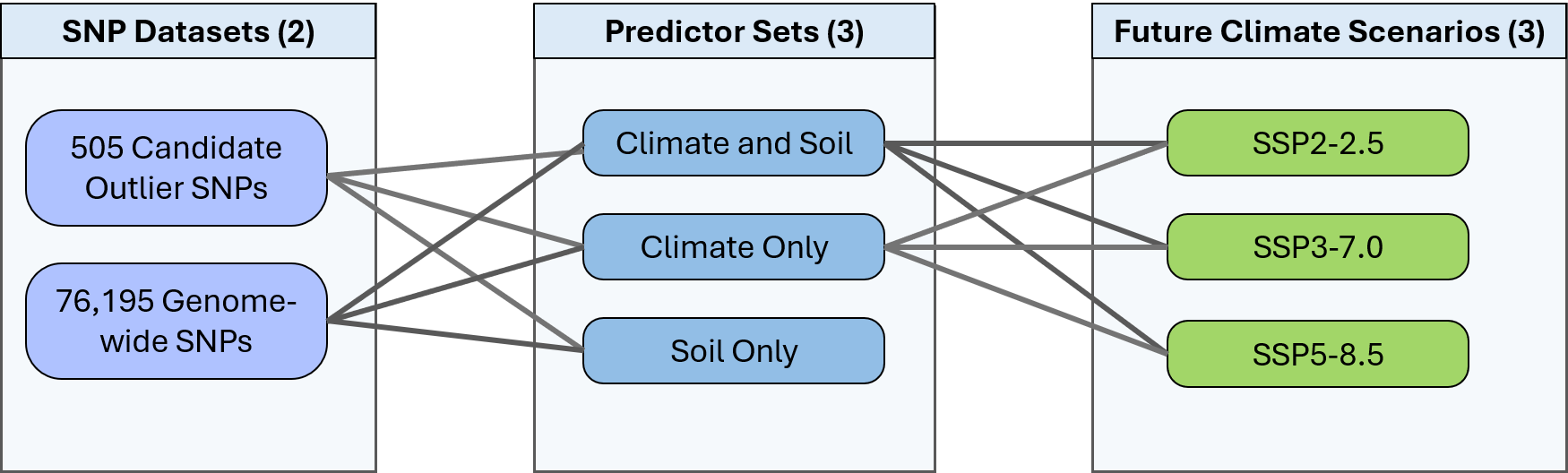

**Figure S5:** Conceptual framework showing the different combinations of SNP sets, environmental predictors, and climate change scenarios used in gradient forest models. To build models of genomic turnover, we used all combinations of SNP sets (2) and predictor sets (3) for a total of 6 models. To predict genomic offset under future climate scenarios, we used 2 SNP sets, 2 predictor sets, and 3 climate scenarios for a total of 12 offset models. The soil-only gradient forest model was not used to estimate genomic offset because future soil conditions were unavailable.

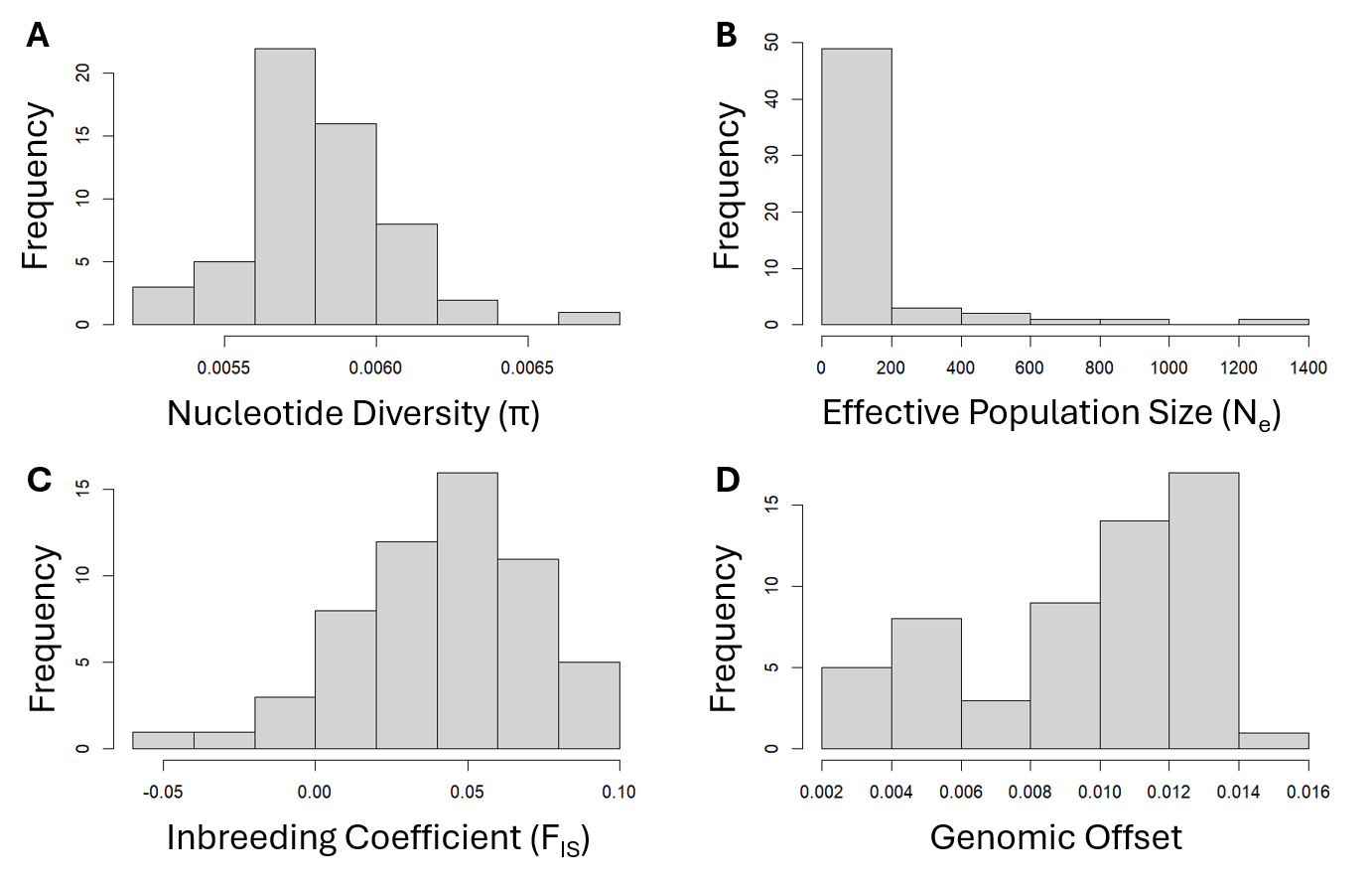

**Figure S6:** Histograms showing the distribution of population genetics summary statistics across the 57 sampled populations (n = 642) for (A) nucleotide diversity, (B) effective population size, (C) inbreeding coefficient, and (D) genomic offset.

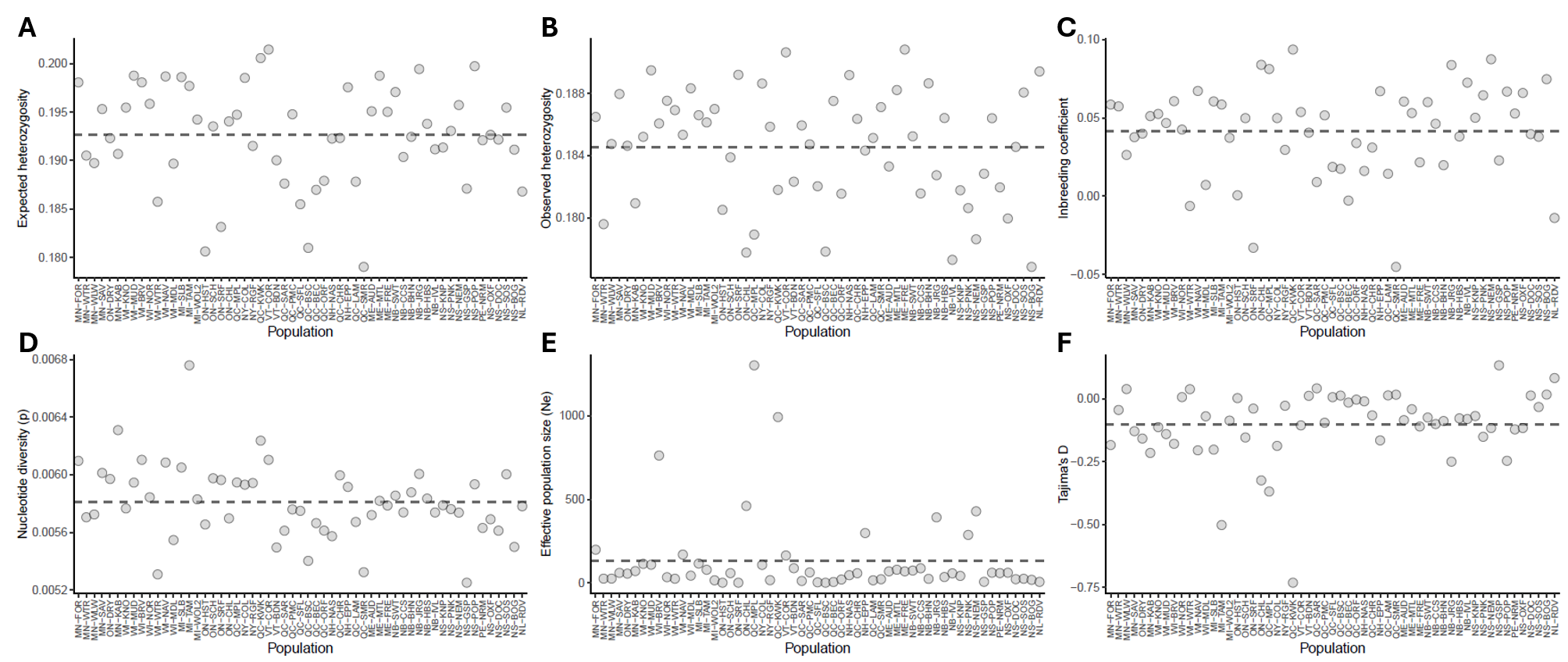

**Figure S7:** Population summary statistics for 57 black ash populations containing at least 4 individuals. Populations are ordered from west to east by longitude. Metrics include (A) expected heterozygosity, (B) observed heterozygosity, (C) inbreeding coefficient (F_IS_), (D) nucleotide diversity (π), (E) effective population size (N_e_), and (F) Tajima’s D. Each point represents an individual population, and dashed horizontal lines indicate the mean across populations.

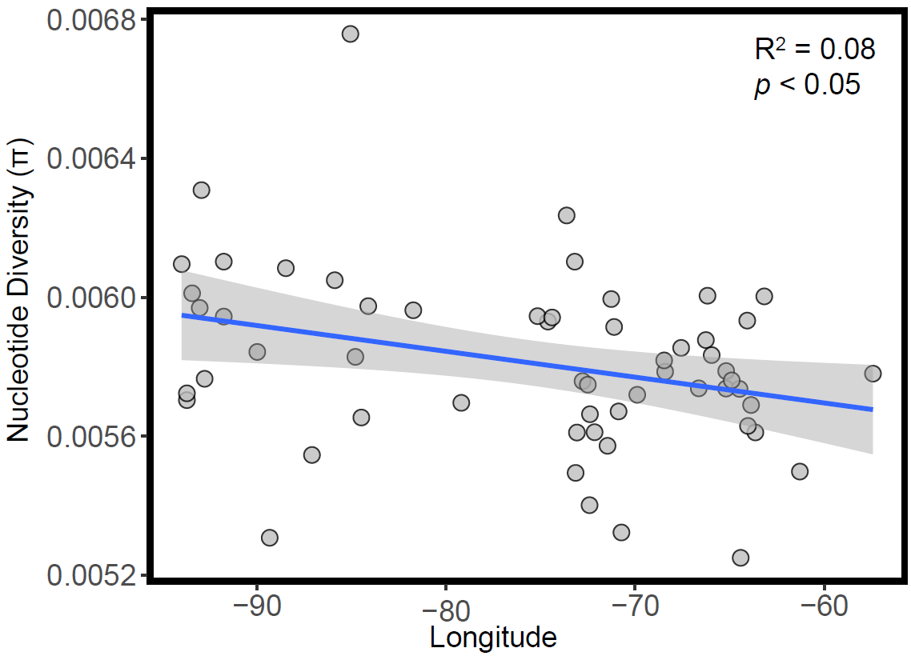
**Figure S8:** Linear regression between population longitude and nucleotide diversity for the 57 sampled populations (n = 642). Each point represents the mean value for one population. The solid blue line represents the fitted linear regression, and the shaded area is the 95% confidence interval.

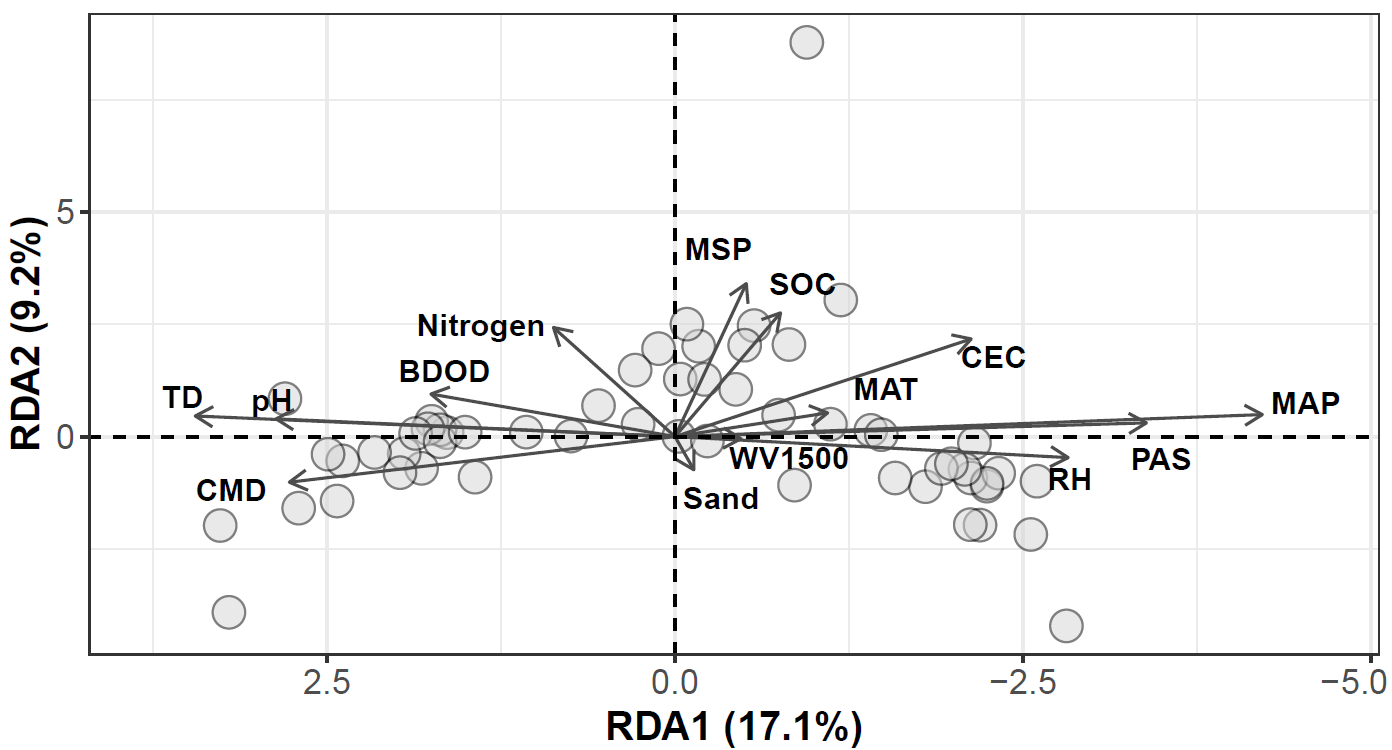
**Figure S9:** Redundancy analysis was performed to assess associations between climate and soil variables with genomic variation for 57 populations. The direction and length of each arrow correspond with the strength of prediction (loading) along each RDA axis. RDA1 describes 15.8% of explainable variance is driven by mean annual precipitation (MAP), continentality (TD) and pH. RDA2 explains 9.9% of genomic variation and is driven primarily by mean summer precipitation (MSP), soil organic carbon (SOC), and nitrogen.

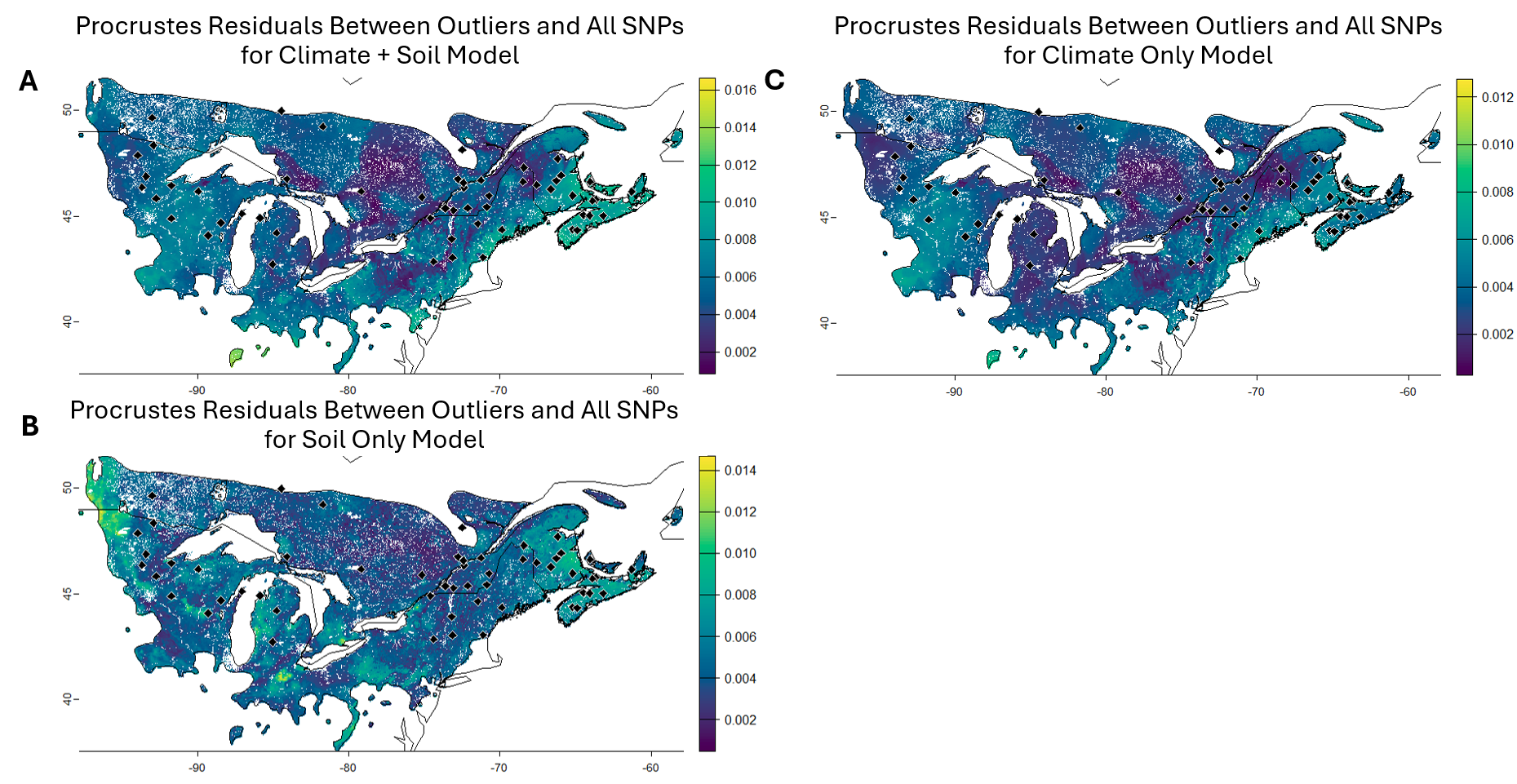

**Figure S10:** Mapped pairwise comparisons of predicted patterns of spatial turnover in genetic composition from GF models fit to environmental associated SNPS or all SNPS using (A) climate and soil variables, (b) only climate variables, or (C) only soil variables. Each raster cell is colored by the Procrustes residuals for the model comparison, with lighter shading indicating greater differences in predicted geographic patterns between the models.

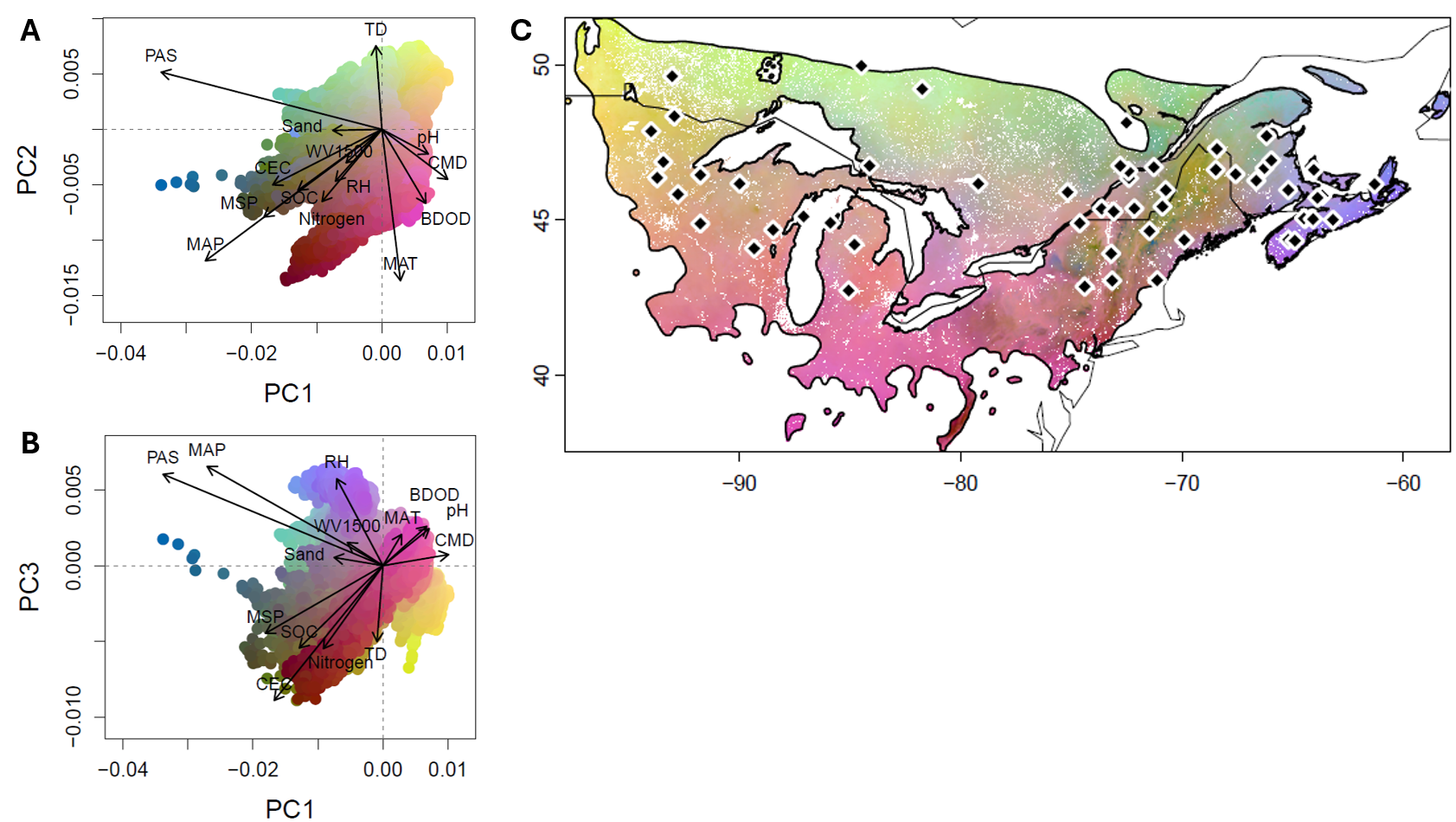

**Figure S11:** (A,B) Principal component analysis (PCA) of scaled climate and soil variables weighted by their importance in predicting genetic variation in the GF model. Each point represents a raster cell and is colored according to its position in environmental PCA space, with the corresponding RGB colors shown in panel C. The GF model displayed here was created using all SNPs and all climate and soil variables. (C) Map of genetic turnover predicted by gradient forest for all SNPs. GF predictions of genomic composition for each raster cell were summarized using the first three principal components, which were assigned to the red, green, and blue color channels, respectively. Areas with similar colors are predicted to have similar genomic composition based on contemporary climate and soil conditions, whereas differences in color indicate differences in predicted genomic composition.

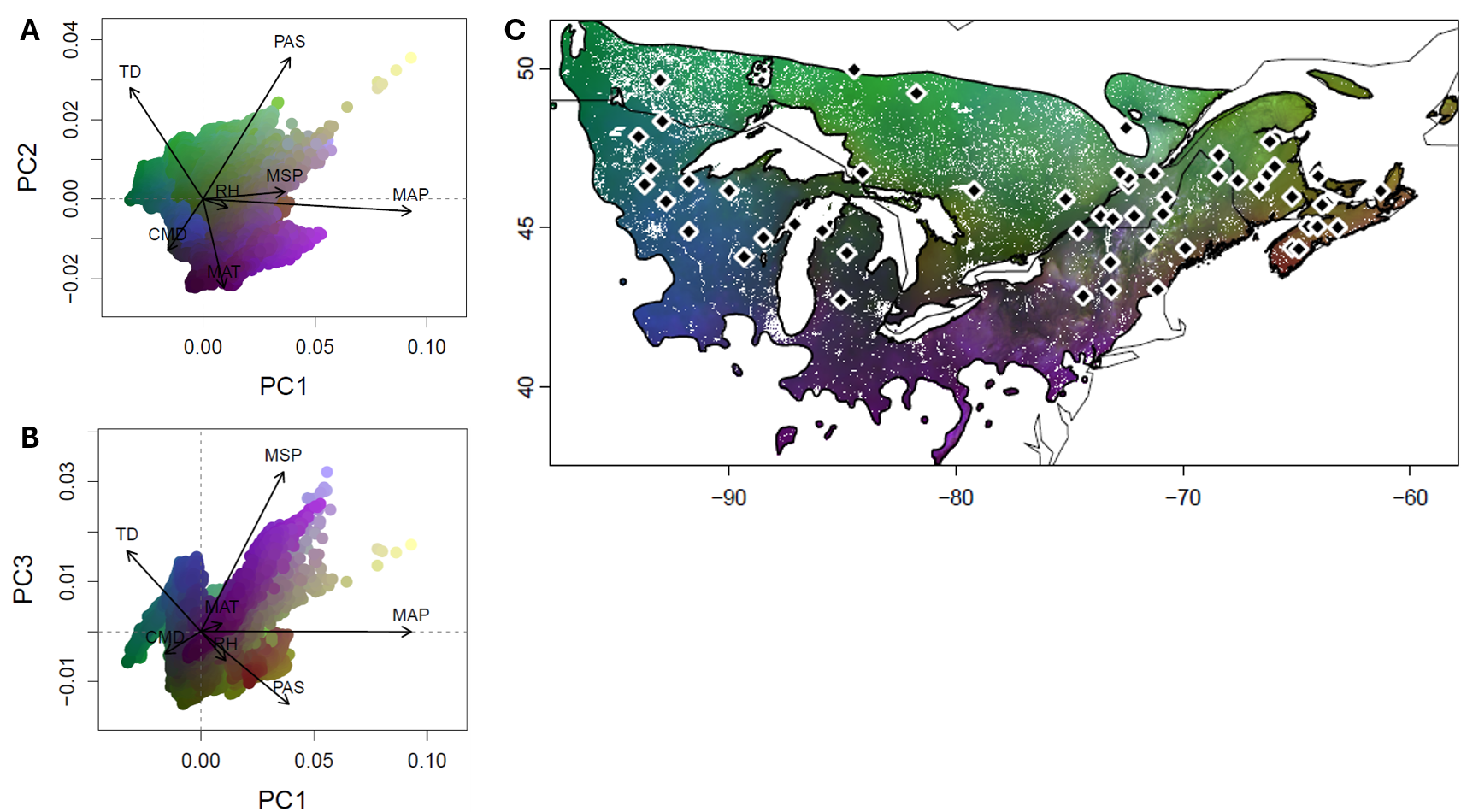

**Figure S12:** (A,B) Principal component analysis (PCA) of scaled climate variables weighted by their importance in predicting genetic variation in the GF model. Each point represents a raster cell and is colored according to its position in environmental PCA space, with the corresponding RGB colors shown in panel C. The GF model displayed here was created using environmentally associated SNPs and only climate variables. (C) Map of genetic turnover predicted by gradient forest for all SNPs. GF predictions of genomic composition for each raster cell were summarized using the first three principal components, which were assigned to the red, green, and blue color channels, respectively. Areas with similar colors are predicted to have similar genomic composition based on contemporary climate conditions, whereas differences in color indicate differences in predicted genomic composition.

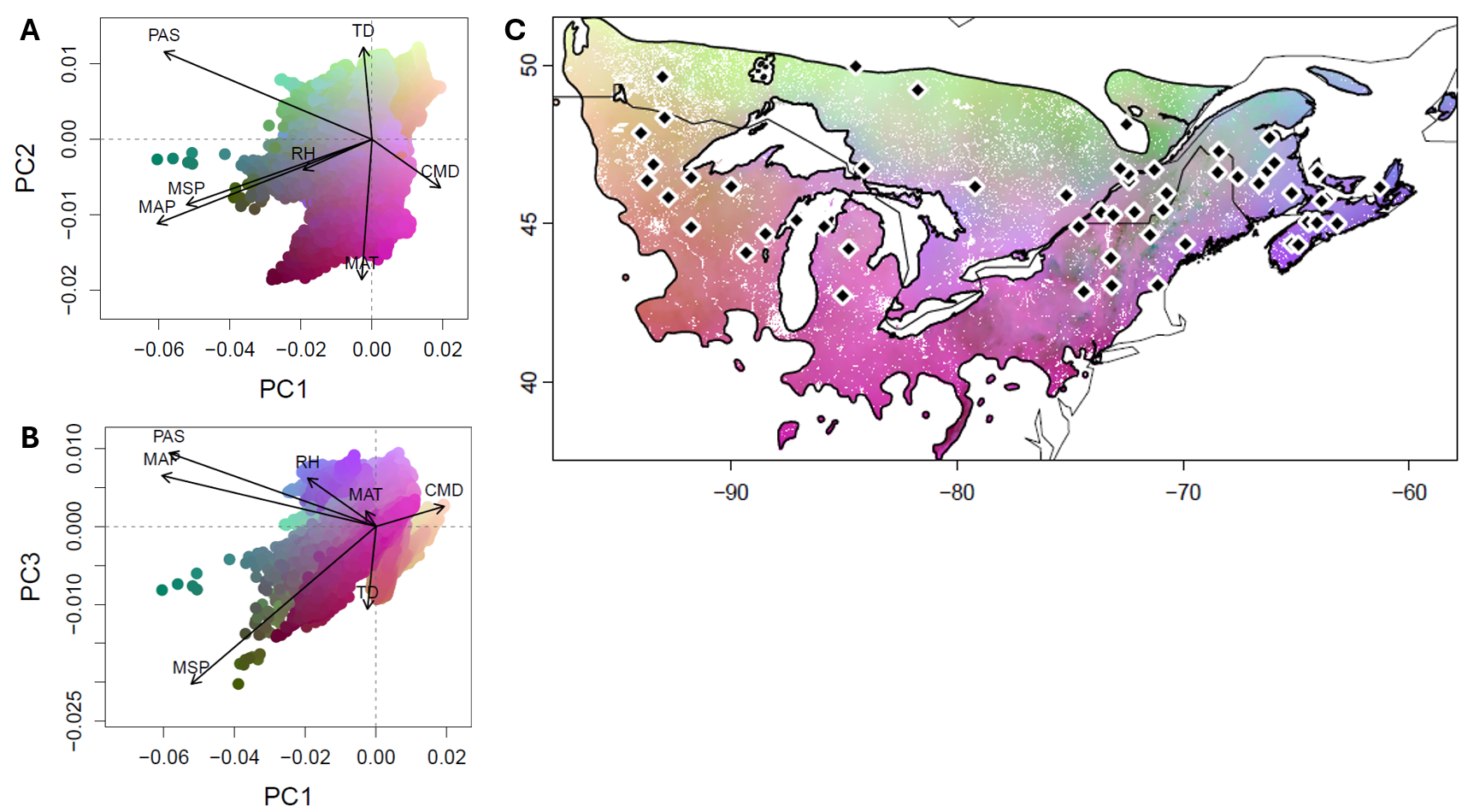

**Figure S13:** (A,B) ) Principal component analysis (PCA) of scaled climate variables weighted by their importance in predicting genetic variation in the GF model. Each point represents a raster cell and is colored according to its position in environmental PCA space, with the corresponding RGB colors shown in panel C. The GF model displayed here was created using all SNPs and only climate variables. (C) Map of genetic turnover predicted by gradient forest for all SNPs. GF predictions of genomic composition for each raster cell were summarized using the first three principal components, which were assigned to the red, green, and blue color channels, respectively. Areas with similar colors are predicted to have similar genomic composition based on contemporary climate conditions, whereas differences in color indicate differences in predicted genomic composition.

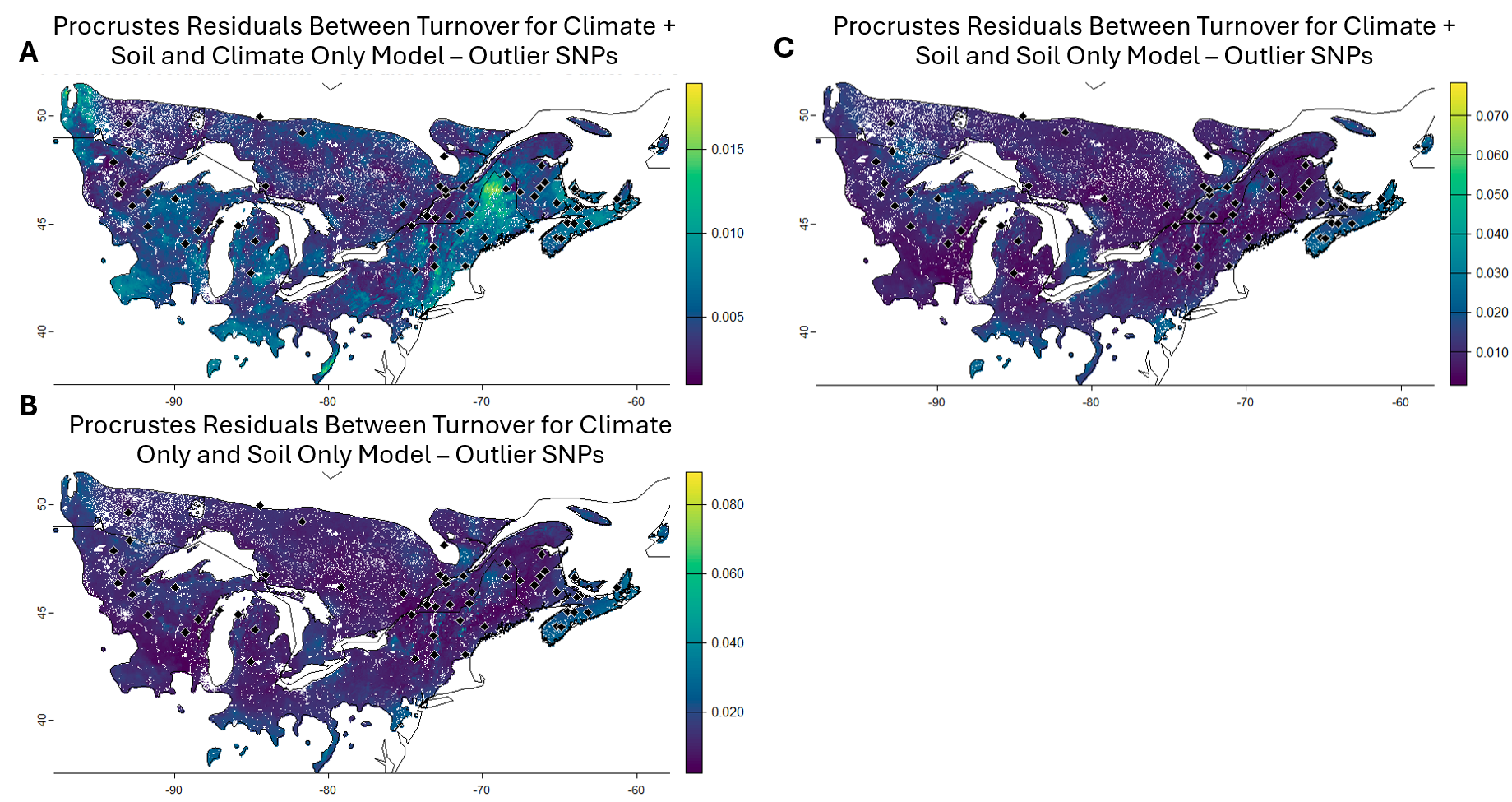

**Figure S14**: Mapped pairwise comparisons of predicted patterns of spatial turnover in genetic composition from GF models fit to environmentally associated SNPS comparing (A) climate and soil variables to climate only, (b) climate and soil variables to soil only, or (C) climate only variables to soil only. Each raster cell is colored by the Procrustes residuals for the model comparison, with lighter shading indicating greater differences in predicted geographic patterns between the models.

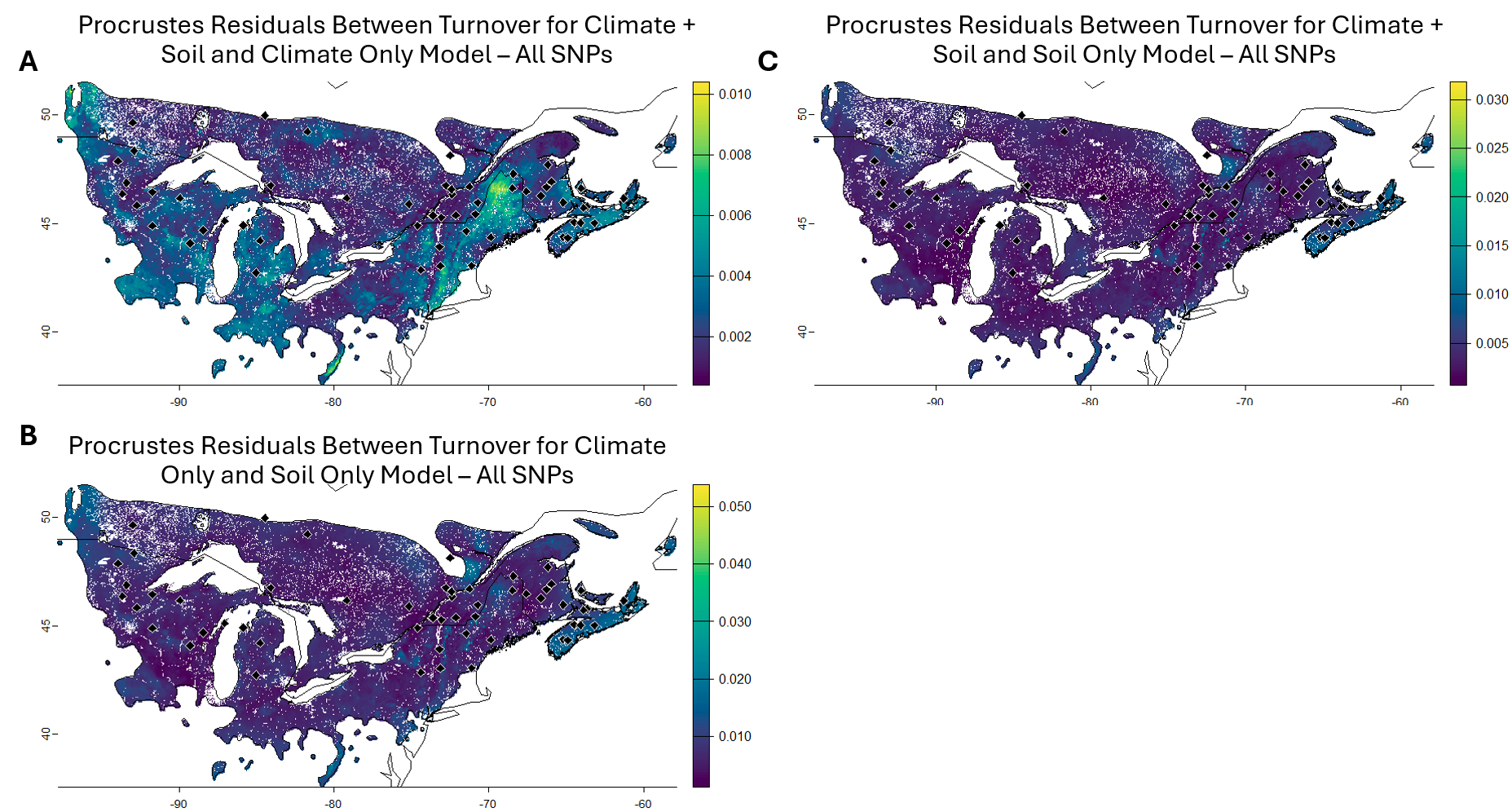

**Figure S15:** Mapped pairwise comparisons of predicted patterns of spatial turnover in genetic composition from GF models fit to all SNPS comparing (A) climate and soil variables to climate only, (b) climate and soil variables to soil only, or (C) climate only variables to soil only. Each raster cell is colored by the Procrustes residuals for the model comparison, with lighter shading indicating greater differences in predicted geographic patterns between the models.

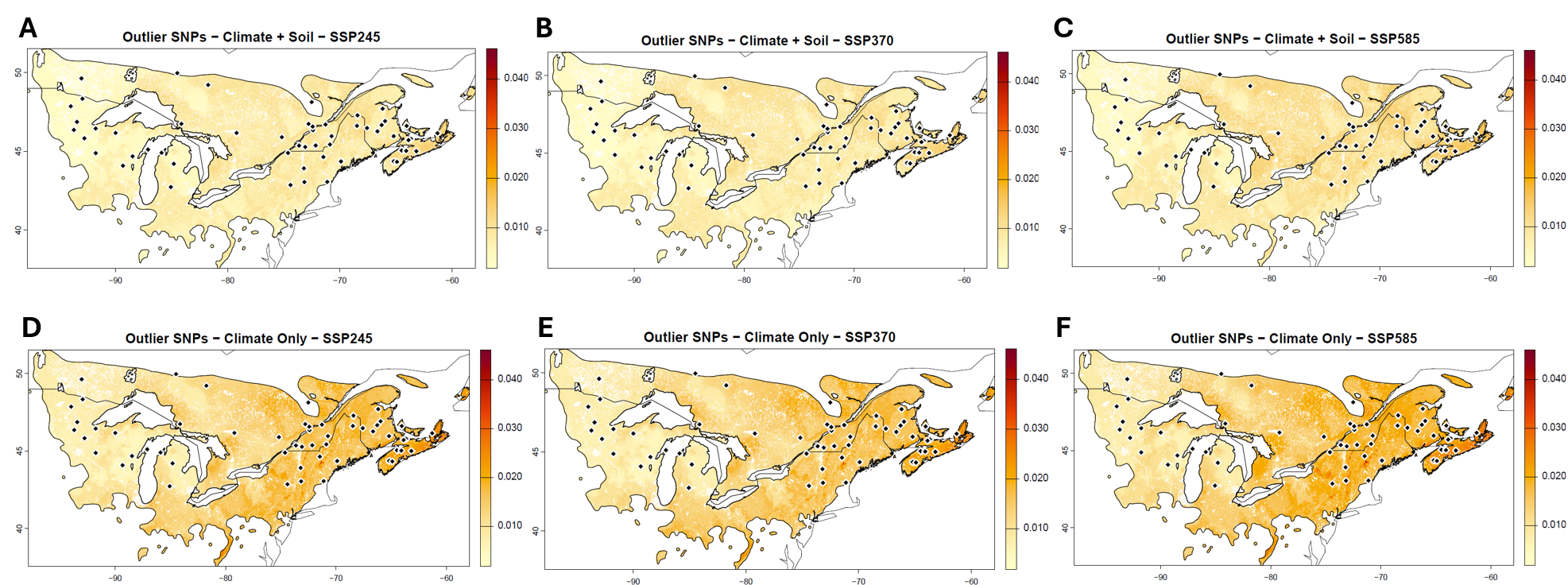

**Figure S16:** Genomic offset predictions under future emissions scenarios SSP245 (A,D), SSP370 (B,E), and SSP585 (C,F) based on environmentally SNPs. Each raster cell is colored by the Euclidean distance between the current genomic composition and the genomic composition predicted to be well-adapted under future conditions. Red indicates higher potential maladaptation. Offset estimates in panels A, B, and C were created using climate and soil variables as input, while offsets in panels D, E, and F, were created using only climate data.

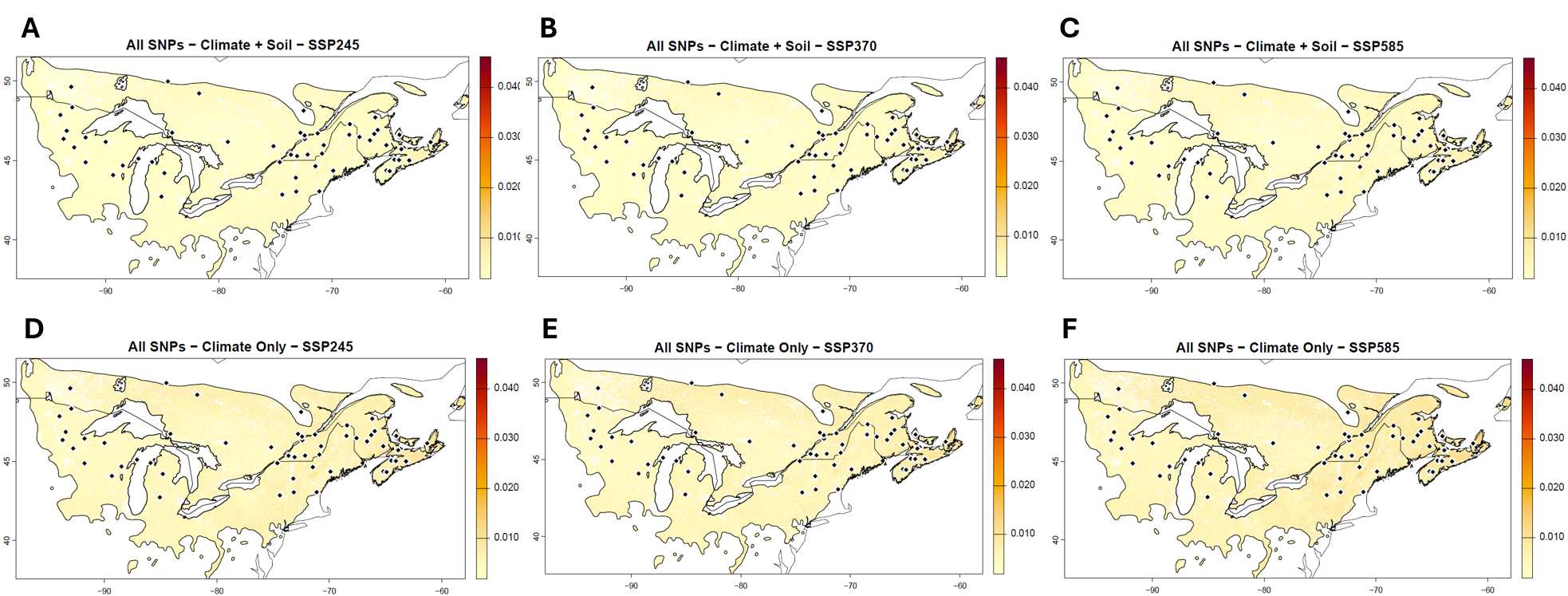

**Figure S17:** Genomic offset predictions under future emissions scenarios SSP245 (A,D), SSP370 (B,E), and SSP585 (C,F) based on all SNPs. Each raster cell is colored by the Euclidean distance between the current genomic composition and the genomic composition predicted to be well-adapted under future conditions. Red indicates higher potential maladaptation. Offset estimates in panels A, B, and C were created using climate and soil variables as input, while offsets in panels D, E, and F, were created using only climate data.

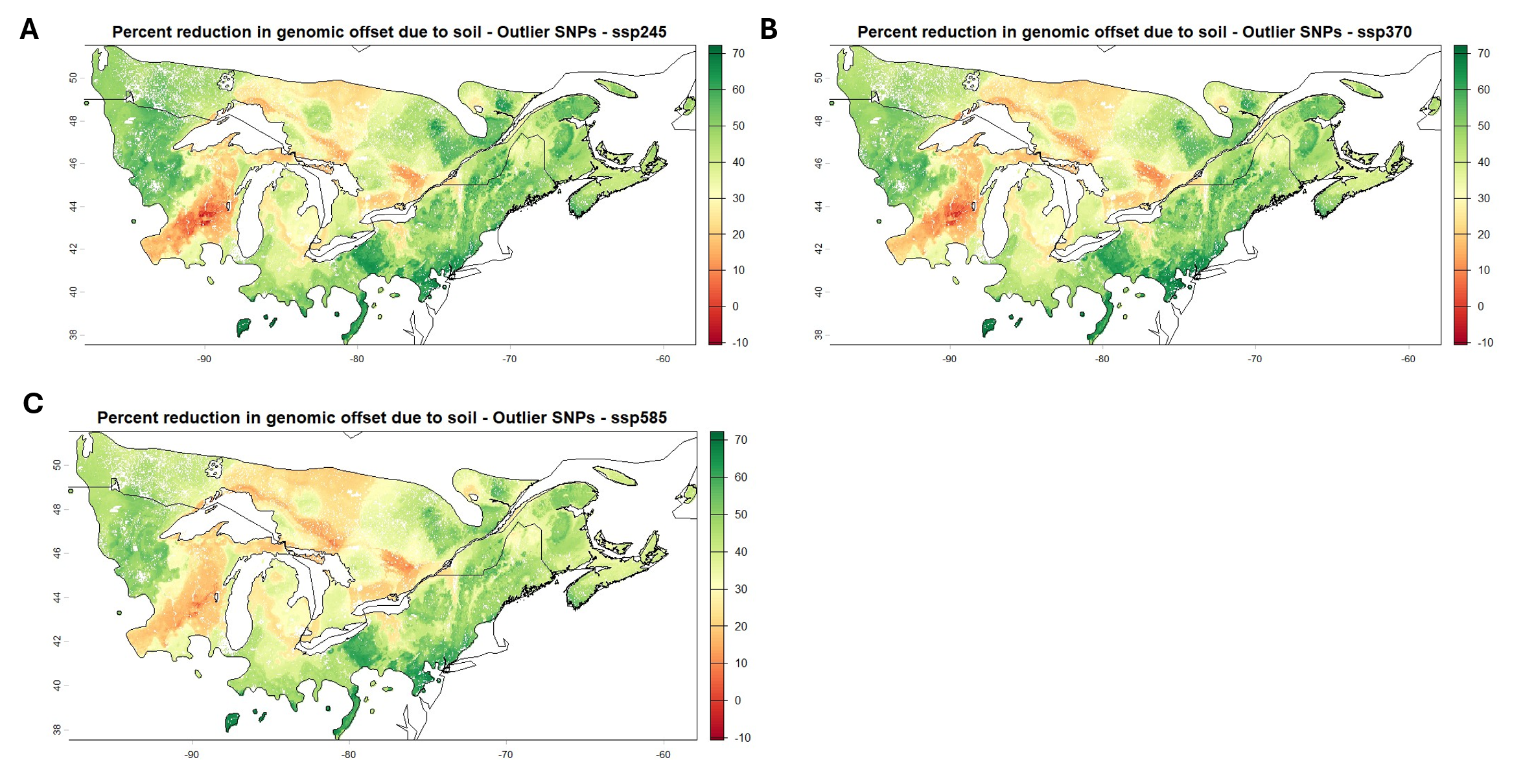

**Figure S18:** The percent reduction in genomic offset between the predictions in made using either climate and soil data or only climate data under SSP245 (A), SSP370 (B), and SSP585 (C). Green areas indicate a reduction in predicted genomic offset when soil variables are included in GF models, whereas dark red indicates an increase in predicted offset when soil variables are included.

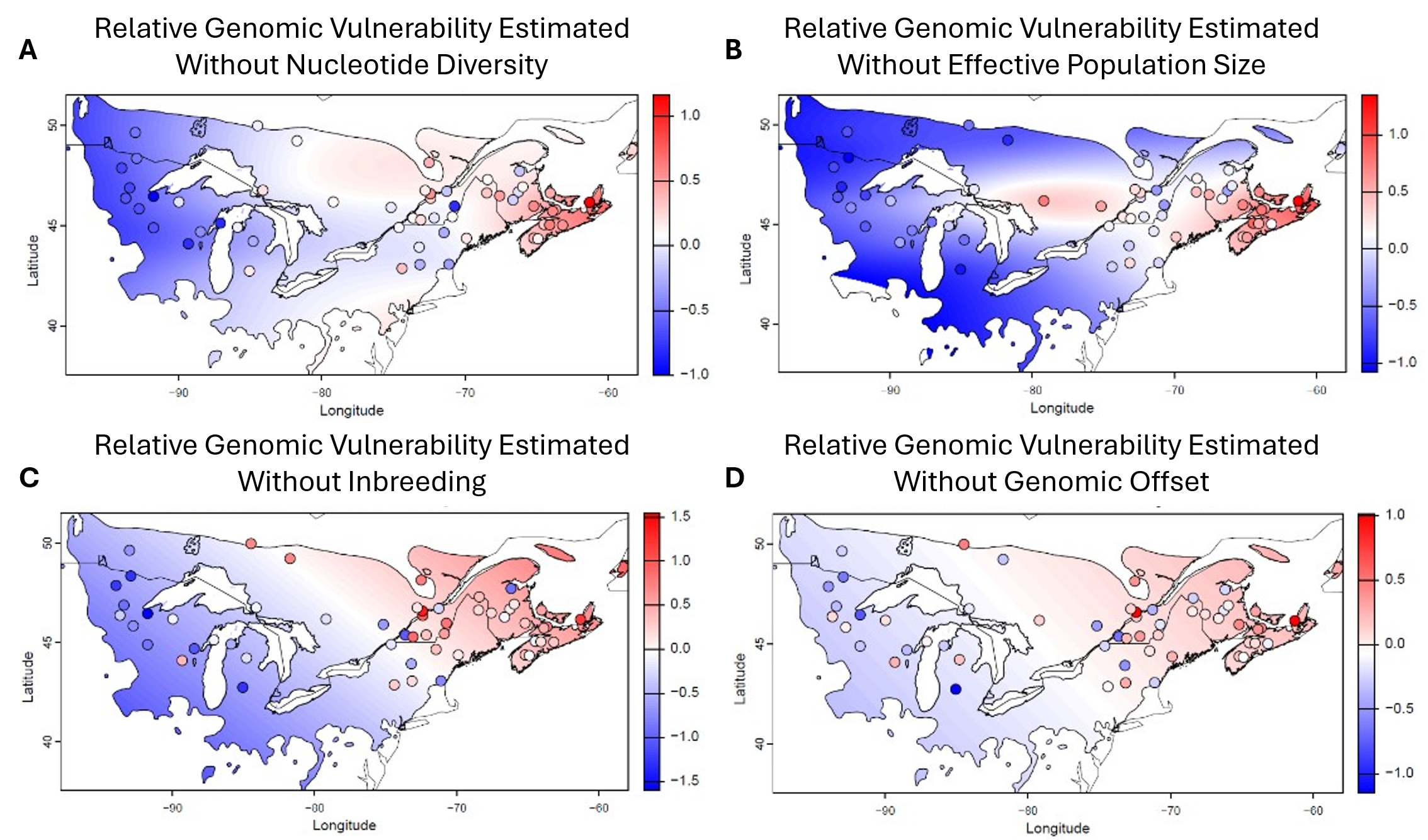

**Figure S19:** Sensitivity of relative genetic vulnerability patterns to individual components of the vulnerability index. Population-level genetic vulnerability was calculated by summing z-score-standardized metrics of inbreeding coefficient, nucleotide diversity, effective population size, and genomic offset predicted using climate and soil variables under the SSP5-8.5 emissions scenario. Each panel shows the vulnerability index recalculated after excluding one metric: (A) nucleotide diversity, (B) Effective population size, (C) inbreeding coefficient, and (D) genomic offset. Red indicates populations with relatively higher genetic vulnerability, reflecting the combined effects of reduced genetic variation, smaller effective population size, increased inbreeding, and greater predicted maladaptation, as represented by the metrics included in each index. Continuous surfaces were generated using thin-plate spline (TPS) interpolation (Duchon, 1976), which estimates a smooth surface from spatially distributed population values to visualize broad geographic patterns in relative genetic vulnerability.
